# Integrated open-source tools for comprehensive, platform-agnostic cancer genome analysis with oncoanalyser

**DOI:** 10.64898/2026.12.03.770509

**Authors:** Peter Priestley, Charles Shale, Stephen Watts, Thomas Garrety, Julian van Toledo, Joris Schoonderwoerd, Junran Cao, Stefan Dentro, Rayan Hassaine, Reece Jones, David Koetsier, Tim Lavers, Hong Wing Lee, Matias Mendeville, Luan Nguyen, Daphne van Beek, Erik van Dijk, Ymke van der Pol, Joseph Usset, Francisco Martínez-Jiménez, Oliver Hofmann, Joep de Ligt, Ewart de Bruijn, Edwin Cuppen

## Abstract

Whole-genome and transcriptome sequencing increasingly drive cancer research and diagnostics, yet somatic analysis relies on fragmented single-purpose tools or closed solutions tuned to one sequencing chemistry. We describe a suite of interoperating open-source tools, wrapped in the Nextflow oncoanalyser pipeline, for comprehensive tumour DNA and RNA analysis. The tools call all somatic and germline variant classes; resolve purity, ploidy, complex rearrangements and biallelic drivers; and characterize mutational signatures, MSI, TMB, HRD, HLA type and loss, neoepitopes, immune repertoires, telomere length, viral integration and tissue of origin. Sample-specific error models allow identical callers and settings for Illumina, Ultima Genomics and Roche data. 93% of SNVs in 6 cell lines were shared across platforms and small-variant F1 scores on the HG008 truth set were 0.84-0.97. We demonstrate utility for paired tumour-normal, tumour-only, FFPE, panel and ctDNA modes. The pipeline suits large-scale cohort standardization and routine interpretation of cancer genomes, supporting clinical diagnostics and precision oncology research.

## Introduction

Genomic characterization is rapidly maturing as a key diagnostic modality in clinical oncology^1–7^. Comprehensive genomic profiling (CGP) with targeted panels is already widely used in routine practice as a versatile, cost-efficient molecular test. With decreasing sequencing costs, whole genome sequencing (WGS) is emerging as a scalable, one-size-fits-all alternative. Unlike panels or exomes, WGS captures the full spectrum of coding, noncoding and structural variants, enabling detection of a growing number of increasingly complex actionable biomarkers with demonstrated benefits over other methods^8–13^. WGS is already part of routine diagnostics for paediatric malignancies and acute myeloid leukaemia (AML) in an increasing number of countries, where its cost approaches that of the stacked standard-of-care tests^14^. Although WGS remains more costly than targeted approaches for other indications^15,16^, recent technological innovations^17^ and novel short-read sequencing approaches^18,19^ are increasing throughput and lowering reagent costs per sample.

Beyond diagnostics, WGS data inform translational research into tumourigenesis^20,21^, metastatic evolution^22,23^, novel therapeutic targets^24^ and mechanisms of treatment resistance^25,26^. Emerging biomarkers increasingly integrate multiple genomic features, which requires analysis solutions that combine clinical reliability with research flexibility and go beyond cataloguing variants to provide biological and clinical insight.

Many somatic variant callers have been developed, each optimized for specific variant types, such as small variants (e.g. Strelka2^27^, Mutect2^28^), copy number alterations (e.g. CNVnator^29^, FREEC^30^) and structural variants (SV) (e.g. Manta^31^, GRIDSS2^32^). Ensemble approaches that combine multiple tools are commonly used to increase confidence^20,33^, but they add computational burden, maintenance complexity and downstream filtering logic, which limits scalability. Moreover, ensembles mainly suppress tool-specific false positives rather than exploit the strengths of individual algorithms, which can reduce sensitivity in complex regions or for low-frequency subclonal variants^2,34^. Most tools are also benchmarked on genome-wide metrics rather than optimized for the variants that matter most in diagnostics, such as hotspot mutations, pathogenic fusions or subclonal resistance alleles. Community workflows such as Sarek^35^ wrap many of these open-source tools in an easily deployable pipeline, but their flexibility makes clinical harmonization harder, and custom solutions are still needed to extract the information required for clinical interpretation and reporting.

Clinical and research users increasingly ask higher-order questions that require integrated analyses. Determining biallelic inactivation of tumour suppressor genes, reconstructing the neoantigen landscape, assessing homologous recombination deficiency (HRD) or microsatellite instability (MSI) and identifying viral integrations all require multiple analytical modules to work together. Purpose-built tools exist for many of these analyses, but they often function in isolation, which makes it difficult to derive comprehensive, interpretable results in a standardized and scalable way.

A further challenge is support for different sequencing platforms. Illumina sequencing by synthesis has long dominated the field, so most analysis solutions are optimised for its data, with the closed-source DRAGEN platform^36^ providing the most comprehensive solution. Such tools do not automatically work for other platforms, which produce different read formats (e.g. single-end versus paired-end) and have fundamentally different error models (e.g. flow space versus base space). Technology-agnostic deep-learning callers such as DeepVariant^37^ are becoming available, but they are typically limited to SNVs and indels and are not integrated with other analyses.

To address these challenges, we developed the Hartwig WiGiTS tools^38^, a collection of open-source bioinformatics tools that are wrapped in a Nextflow pipeline named oncoanalyser^39^. The pipeline supports a broad range of input types, applications and analysis modes, and goes beyond somatic variant calling to maximize biological and clinical insight from targeted and whole genome and transcriptome sequencing data. A newly developed method, Redux, abstracts technology-specific artefacts so that Illumina sequencing by synthesis^40^, Ultima Genomics flow-based sequencing^19^ and Roche nanopore-based sequencing by expansion^18^ are all supported. By standardizing outputs and integrating the tools, the pipeline streamlines interpretation and reporting while retaining flexibility for research, enabling precision oncology at scale.

## Results

### General principles

Because benchmarks, clinical validations and research applications of individual WiGiTS components^38^ have been published previously^12,21,22,32,41–46^, we focus here on the integrative architecture and functionality of the tools as part of the oncoanalyser pipeline as a whole^39^.

The WiGiTS tools were initially developed for high-depth Illumina WGS of paired tumour–normal samples, with defaults assuming paired-end 2×150 bp reads, ∼100× tumour and ∼35× normal coverage, and a recommended minimum tumour purity of 20%. The pipeline was subsequently adapted to the Ultima Genomics UG100 Solaris I system, which produces ∼300 bp single-end reads with flow-based chemistry^19^, and to the Roche AXELIOS 1, which uses sequencing by expansion (SBX) with nanopore-based detection and produces single-end reads of 200–300 bp in high-accuracy duplex mode^18^. For transcriptomic analyses, the pipeline integrates RNA-seq data from ribosomal RNA-depleted total RNA from the same tumour.

DNA reads are aligned with BWA-MEM2^47^, but oncoanalyser also accepts pre-aligned BAM or CRAM files^48^ from platform-specific aligners. All tools have been validated for GRCh37 and GRCh38. RNA-seq reads are aligned with STAR^49^.

The pipeline also supports tumour-only WGS and targeted sequencing data (e.g. large gene panels or exomes), although some annotations (such as germline variant calls, germline HLA typing and biallelic event reconstruction) depend on a matched normal or genome-wide coverage. Targeted assays require panel-specific normalisation files to correct coverage biases and filter assay-specific artefacts; these are provided for common panels such as TSO500, and a training mode creates them for custom panels.

Outputs follow community standards, including the Variant Call Format (VCF)^50^ and HGVS nomenclature^51^, consistent with Global Alliance for Genomics and Health (GA4GH) guidelines. All source code is open source (WiGiTS under GPL-3.0, oncoanalyser under the MIT license), version-controlled, documented and publicly available at https://github.com/hartwigmedical/hmftools and https://github.com/nf-core/oncoanalyser/. The oncoanalyser v3.0 components (Fig. 1a,b; Table 1) and supported assays and sequencing technologies (Fig. 1c) are described below.

**Figure 1:**
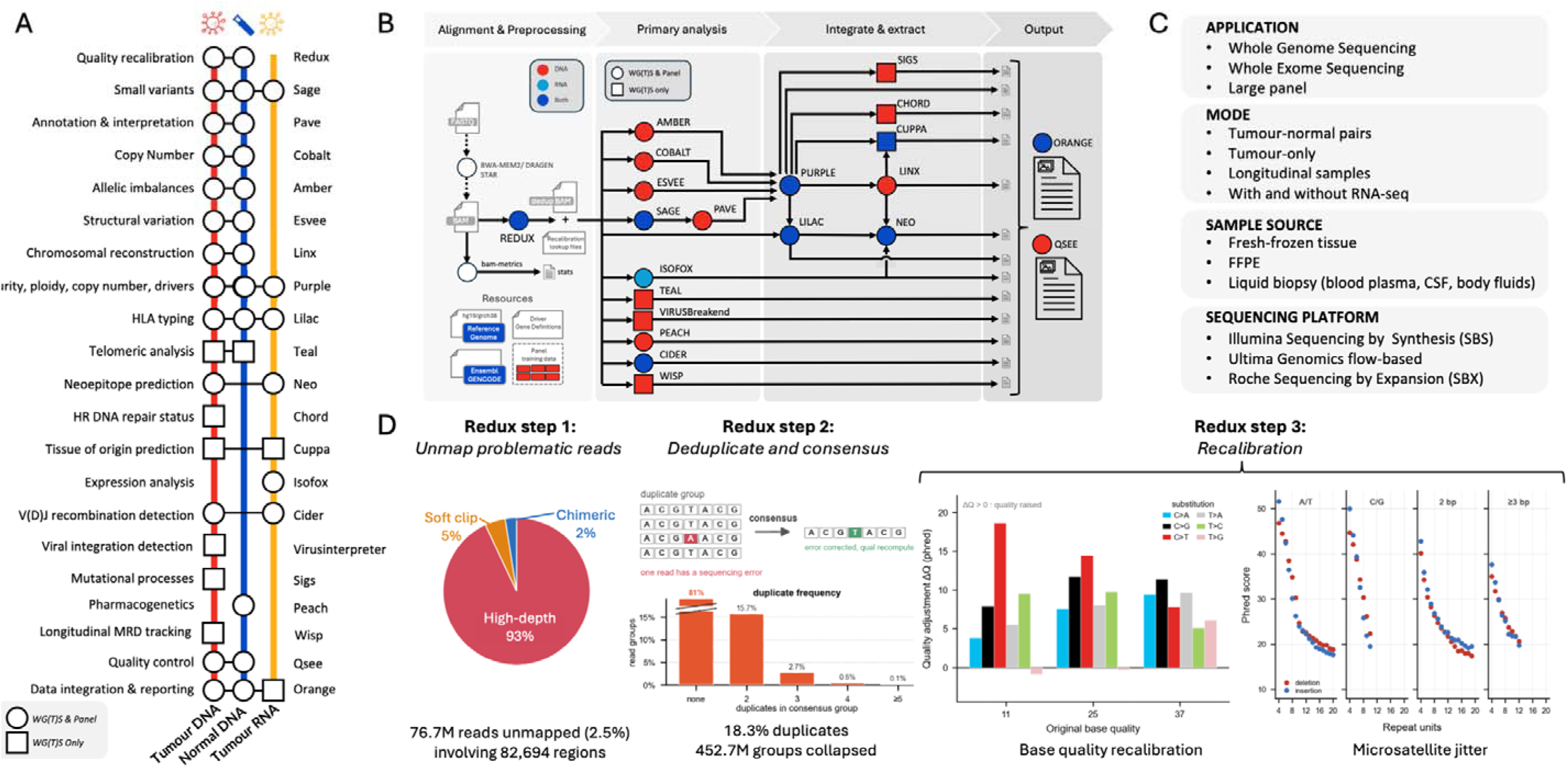
Schematic overview of **a)** the WiGiTS components in oncoanalyser v3.0, their function, and the types of data (tumour DNA, normal DNA, tumour RNA) that can be used as input, **b)** the oncoanalyser pipeline with tool dependencies and crosstalk, **c)** sample sources, analysis modes, applications, and sequencing technologies that are supported, and **d)** Redux tool functionality enabling sample source and sequencing platform-agnostic data processing. Example data is for a sample analysed on the Illumina platform.

**Table 1:**
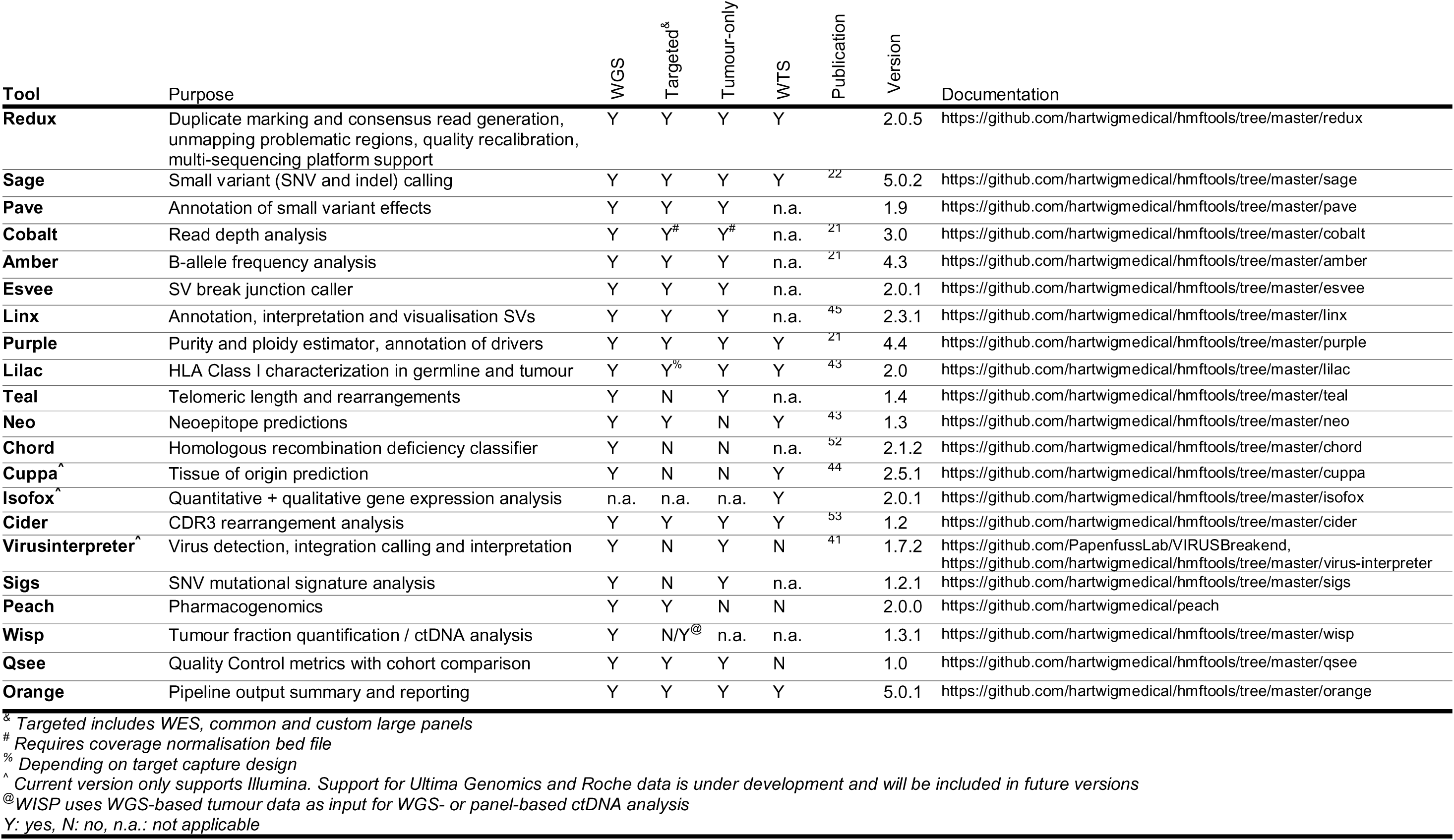
WiGiTS tools in oncoanalyser 3.0.0 and their characteristics.

| **Tool** | Purpose | WGS | Targeted<sup>&</sup> | Tumour-only | WTS | Publication | Version | Documentation |
|---|---|---|---|---|---|---|---|---|
| **Redux** | Duplicate marking and consensus read generation, unmapping problematic regions, quality recalibration, multi-sequencing platform support | Y | Y | Y | Y |  | 2.0.5 | https://github.com/hartwigmedical/hmftools/tree/master/redux |
| **Sage** | Small variant (SNV and indel) calling | Y | Y | Y | Y | <sup>22</sup> | 5.0.2 | https://github.com/hartwigmedical/hmftools/tree/master/sage |
| **Pave** | Annotation of small variant effects | Y | Y | Y | n.a. |  | 1.9 | https://github.com/hartwigmedical/hmftools/tree/master/pave |
| **Cobalt** | Read depth analysis | Y | Y<sup>#</sup> | Y<sup>#</sup> | n.a. | <sup>21</sup> | 3.0 | https://github.com/hartwigmedical/hmftools/tree/master/cobalt |
| **Amber** | B-allele frequency analysis | Y | Y | Y | n.a. | <sup>21</sup> | 4.3 | https://github.com/hartwigmedical/hmftools/tree/master/amber |
| **Esvee** | SV break junction caller | Y | Y | Y | n.a. |  | 2.0.1 | https://github.com/hartwigmedical/hmftools/tree/master/esvee |
| **Linx** | Annotation, interpretation and visualisation SVs | Y | Y | Y | n.a. | <sup>45</sup> | 2.3.1 | https://github.com/hartwigmedical/hmftools/tree/master/linx |
| **Purple** | Purity and ploidy estimator, annotation of drivers | Y | Y | Y | Y | <sup>21</sup> | 4.4 | https://github.com/hartwigmedical/hmftools/tree/master/purple |
| **Lilac** | HLA Class I characterization in germline and tumour | Y | Y<sup>%</sup> | Y | Y | <sup>43</sup> | 2.0 | https://github.com/hartwigmedical/hmftools/tree/master/lilac |
| **Teal** | Telomeric length and rearrangements | Y | N | Y | n.a. |  | 1.4 | https://github.com/hartwigmedical/hmftools/tree/master/teal |
| **Neo** | Neoepitope predictions | Y | Y | N | Y | <sup>43</sup> | 1.3 | https://github.com/hartwigmedical/hmftools/tree/master/neo |
| **Chord** | Homologous recombination deficiency classifier | Y | N | N | n.a. | <sup>52</sup> | 2.1.2 | https://github.com/hartwigmedical/hmftools/tree/master/chord |
| **Cuppa<sup>^</sup>** | Tissue of origin prediction | Y | N | N | Y | <sup>44</sup> | 2.5.1 | https://github.com/hartwigmedical/hmftools/tree/master/cuppa |
| **Isofox<sup>^</sup>** | Quantitative + qualitative gene expression analysis | n.a. | n.a. | n.a. | Y |  | 2.0.1 | https://github.com/hartwigmedical/hmftools/tree/master/isofox |
| **Cider** | CDR3 rearrangement analysis | Y | Y | Y | Y | <sup>53</sup> | 1.2 | https://github.com/hartwigmedical/hmftools/tree/master/cider |
| **Virusinterpreter<sup>^</sup>** | Virus detection, integration calling and interpretation | Y | N | Y | N | <sup>41</sup> | 1.7.2 | https://github.com/PapenfussLab/VIRUSBreakend, https://github.com/hartwigmedical/hmftools/tree/master/virus-interpreter |
| **Sigs** | SNV mutational signature analysis | Y | N | Y | n.a. |  | 1.2.1 | https://github.com/hartwigmedical/hmftools/tree/master/sigs |
| **Peach** | Pharmacogenomics | Y | Y | N | N |  | 2.0.0 | https://github.com/hartwigmedical/peach |
| **Wisp** | Tumour fraction quantification / ctDNA analysis | Y | N/Y<sup>@</sup> | n.a. | n.a. |  | 1.3.1 | https://github.com/hartwigmedical/hmftools/tree/master/wisp |
| **Qsee** | Quality Control metrics with cohort comparison | Y | Y | Y | N |  | 1.0 | https://github.com/hartwigmedical/hmftools/tree/master/qsee |
| **Orange** | Pipeline output summary and reporting | Y | Y | Y | Y |  | 5.0.1 | https://github.com/hartwigmedical/hmftools/tree/master/orange |

*<sup>&</sup> Targeted includes WES, common and custom large panels*
*<sup>#</sup> Requires coverage normalisation bed file*
*<sup>%</sup> Depending on target capture design*
*<sup>^</sup> Current version only supports Illumina. Support for Ultima Genomics and Roche data is under development and will be included in future versions*
*<sup>@</sup>WISP uses WGS-based tumour data as input for WGS- or panel-based ctDNA analysis*
*Y: yes, N: no, n.a.: not applicable*

### BAM/CRAM preprocessing and multi-sequencing platform support

Redux performs a universal first processing step (Fig. 1d) that abstracts sequencing platform, sample, library preparation and aligner artefacts from the BAM, so that all downstream tools can be applied to different sequencing technologies and input materials. Redux first unmaps reads at sites with common alignment errors and removes supplementary reads in problematic regions to reduce downstream artefacts. It then removes amplification bias by UMI-aware or UMI-agnostic deduplication and consensus read generation. Finally, it determines empirical, sample- and thus platform-specific error profiles for base substitutions per trinucleotide context and for indels per microsatellite repeat type and length (Fig. 1d). The resulting deduplicated BAM and recalibration files allow sample-specific base-quality correction, so that samples of variable quality (e.g. fresh frozen versus FFPE) and platforms with different error profiles can be analysed with the same tools and settings.

### Small variant calling

Small variants, including single nucleotide variants (SNVs), multinucleotide variants (MNVs) and short insertions and deletions (indels), are called by **Sage**, a k-mer-based caller that reconstructs unique read contexts (including 10 bp flanks) and assesses variant support in tumour and normal reads independently of local alignment, taking into account tumour-in-normal contamination when present. Sage applies the sample-specific base-quality adjustments from Redux instead of general covariate models and combines multiple quality signals (e.g. MAPQ, BASEQ, read-edge distance, repeat errors) and read classifications (dual, duplex, balanced) to refine call confidence. It natively handles multi-nucleotide events, phases somatic and cancer-related germline variants, and can output IGV^54^-like visualisations of annotated raw reads as interpreted by the caller (Extended Data Fig. 1) for manual inspection.

Variants are classified into four tiers (hotspot, configurable cancer gene panel, high confidence and low confidence), which allows sensitive detection in clinically important but challenging regions (e.g. *H3C14* K28M^55^) without increasing genome-wide false positives. **Pave** annotates variants with HGVS nomenclature and functional impact on coding transcripts, including multi-event and multi-codon effects, population frequencies (gnomAD^56^), panel-of-normals filters for common variants and artefacts, and ClinVar clinical significance^57^.

Sage supports tumour–normal and tumour-only calling and can append additional samples to existing variant files, for example RNA-seq data or longitudinal liquid biopsies for tumour-informed ctDNA detection and minimal residual disease monitoring^58^.

### Structural variation and copy number calling

Structural variation in tumour genomes includes large insertions and deletions, copy number alterations (CNAs), translocations and complex multi-breakpoint events. Most tools detect either CNAs or breakpoints, but reconstructing the rearranged genome and its functional consequences, such as gene fusion, inactivation and amplification, requires integrating both.

WiGiTS integrates these signals with **Purple** at its centre. **Amber** computes tumour B-allele frequencies (BAFs) and **Cobalt** computes normalised read depth. Purple combines these with somatic small variants from Sage and breakpoints from **Esvee** to jointly estimate tumour purity and ploidy (shown in the Orange report; Supplementary Data 1). Purple then infers allele-specific copy number, somatic loss of heterozygosity (LOH), deep deletions, whole-genome duplication (WGD) and arm-level imbalances, annotates somatic variants with tumour-adjusted allele frequencies and subclonality, and uses nucleotide-resolution breakpoints from Esvee to segment rearranged copy-number regions.

Structural variant interpretation and genome reconstruction are performed by **Linx**^45^, which combines phased breakpoints and local assemblies from Esvee with Purple copy number. Graph-based chaining infers the most likely structural topology, enabling detection of complex events, including multi-junction gene fusions that would be missed using SV calls alone; ∼10% of fusions involve multiple rearrangements^45^. Linx also visualises simple and complex events such as chromothripsis, LINE-mediated insertions, breakage-fusion-bridge cycles and extrachromosomal DNA (ecDNA), and its plots of cancer-related events are included in the Orange report (Supplementary Data 1).

**Extended Data Figure 1:**
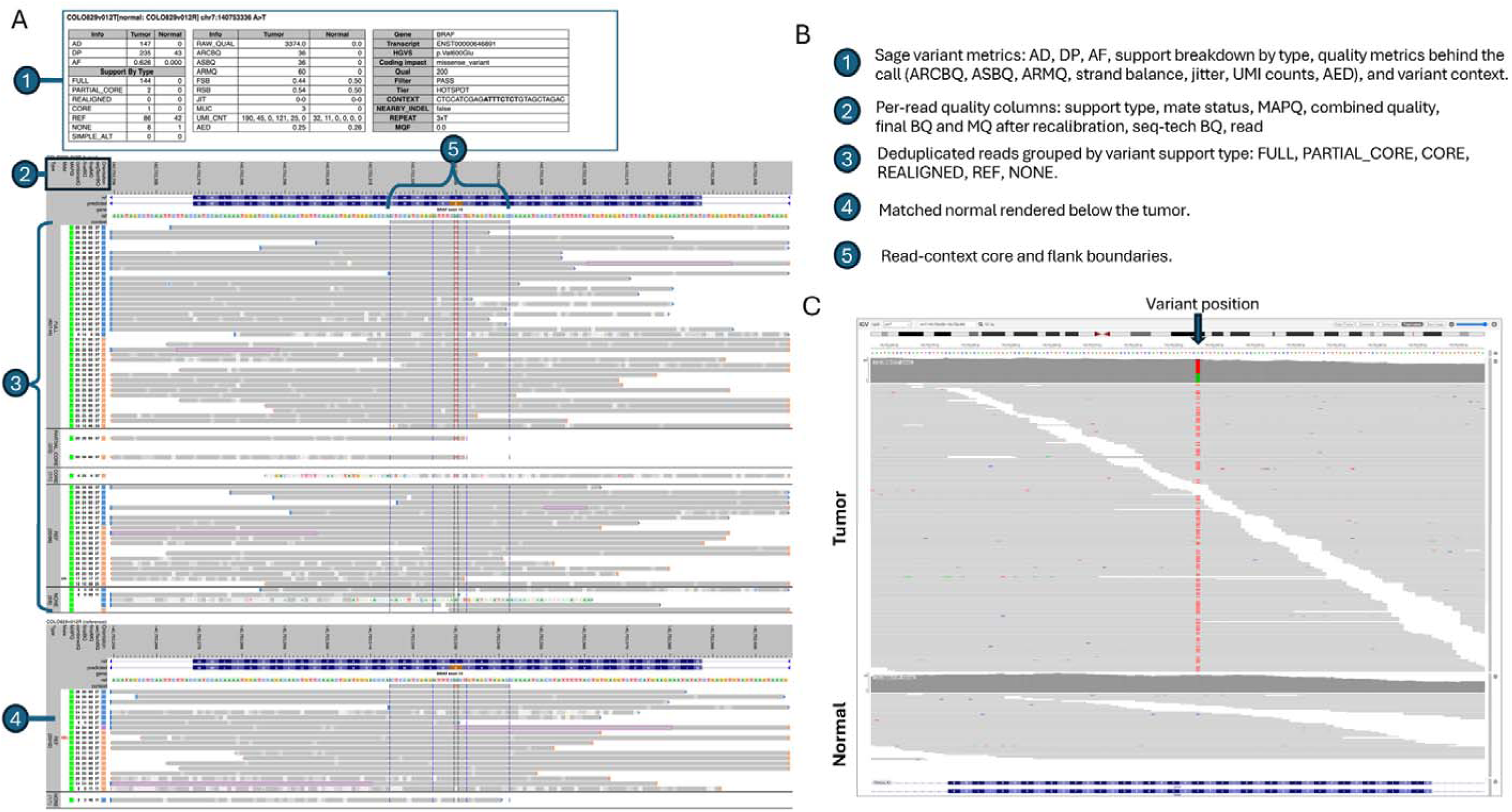
**a)** Sage visualisation of the BRAF p.Val600Glu/chr7:140,753,336 A>T in COLO829T (tumour) versus COLO829R (normal) mapped on GRCh38 provides rich annotation of mapping and variant calling information. Clicking on reads provides additional information, like for example the number of underlying duplicates. **b)** Description of numbered sections; **c)** IGV view of the same variant.

### Consistent genome-wide variant calling across sequencing platforms

The pipeline natively handles data from different biological sources, experimental setups and sequencing platforms. To demonstrate this, we analysed commonly used reference tumour–normal cell line pairs from melanoma (COLO829), breast cancer (HCC1187, HCC1395 and HCC1954) and pancreatic cancer (HG008), each sequenced on all three platforms. For each sample, Redux generated deduplicated BAMs (Ultima data are deduplicated upstream) and derived base recalibration models that were distinct per platform but consistent across samples, and microsatellite jitter models that captured indel error rates which decay with increasing repeat length for mono-, di- and tri-plus-nucleotide repeats (Fig. 2a). These models allowed the same downstream tools and settings to be applied to Illumina, Ultima Genomics and Roche data.

Somatic call sets were highly concordant across platforms for all variant classes (Fig. 2b). Per-sample counts of SNVs, MNVs, indels, SVs and CNAs closely matched between Illumina, Roche and Ultima Genomics, with the largest differences for indels and SVs, the classes most sensitive to read length and platform-specific errors. For the five cell lines combined, 114,668 SNVs (93% of all calls) were called on all three platforms, 4,973 on two, and 1,640 (Illumina), 809 (Roche) and 637 (Ultima Genomics) on one platform only. For indels, 56.0% of calls were common to all three platforms and 75.7% were found on at least two (Fig. 2c). Platform-private SNVs had mutational spectra similar to common calls but were enriched for low VAFs, consistent with stochastic effects around the 10% VAF threshold that was used for these analyses; private indels additionally showed platform-specific homopolymer artefacts (Extended Data Fig. 2), although these occur at substantially lower frequency in coding regions where such homopolymers are uncommon. SV class composition was also highly concordant across platforms (Fig. 2d). The normal cell lines of HCC1187 and HCC1395 carry germline copy-number changes acquired during cell line derivation, which complicate deletion calling and LOH annotation on the chromosomes involved (Supplementary Note).

**Figure 2:**
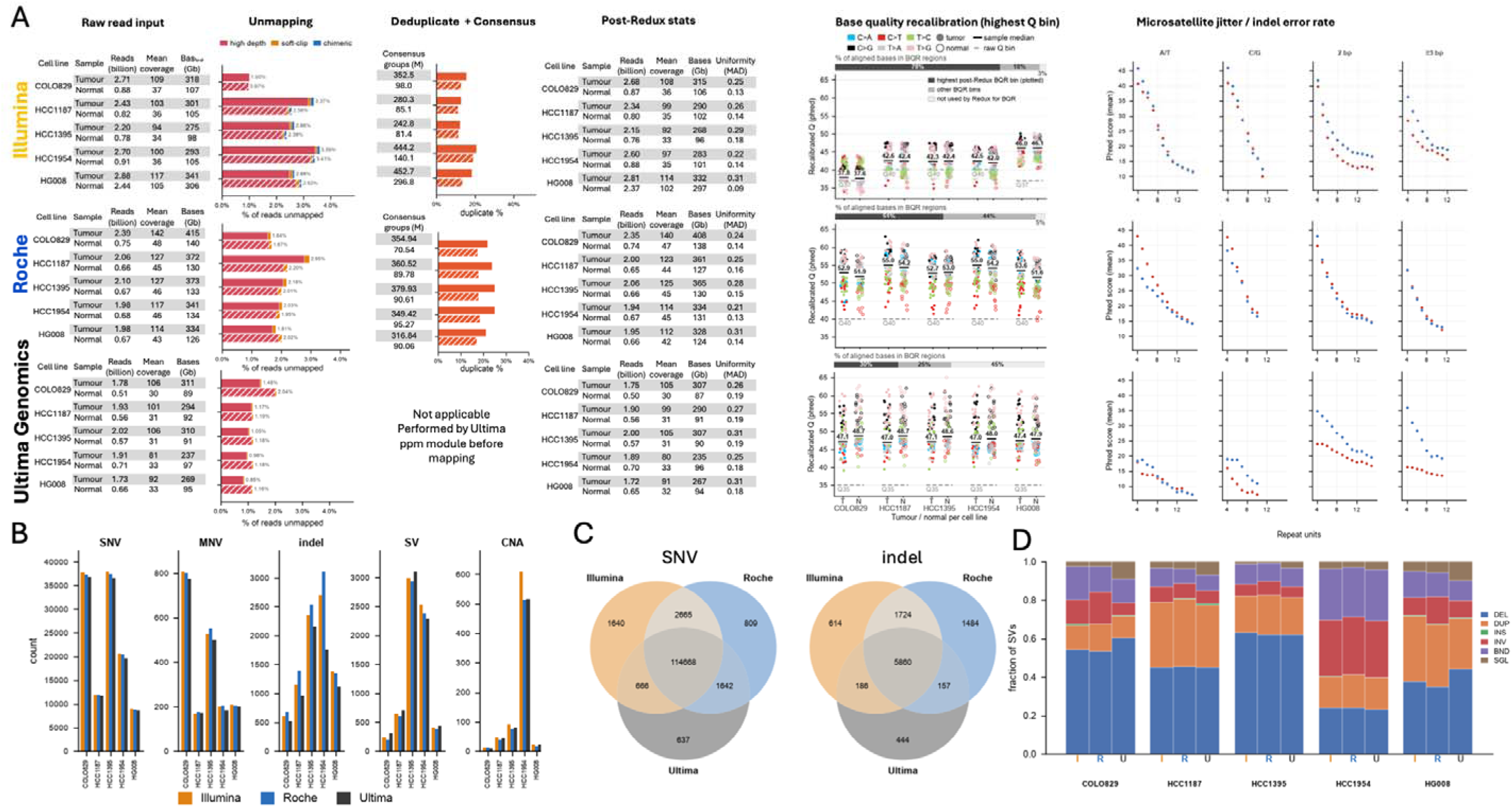
Multi-sequencing platform support. **a)** Redux processing results for paired tumour–normal WGS data (non-downsampled) of COLO829 (Illumina NovaSeq 6000), HCC1187, HCC1395, HCC1954 (Illumina NovaSeq X) and HG008 (Illumina NovaSeq 6000) (Illumina, I, orange), Roche AXELIOS 1 (Roche, R, blue) and Ultima Genomics UG100 Solaris I (Ultima Genomics, U, black). The empirical SNV base-quality recalibration plot represents the average over all substitution classes (each of the 96 individual substitution types shown as coloured dots) per cell line sample. For clarity, only the main (highest) post-Redux quality bin of each technology is shown. Jitter plots summarize insertion (blue) and deletion (red) error rates (Phred scores) as a function of repeat-unit length, split by repeat-unit type. **b)** Quantitative comparison of somatic SNV, MNV, indel, SV and CNA counts called by oncoanalyser across different sequencing platforms (VAF ≥10% for small variants). **c)** Qualitative overlap of SNV and indel calls across sequencing platforms (mutational-spectrum detail for shared and private variants in Extended Data Fig. 2). **d)** Structural-variant class composition per sample and sequencing platform.

**Extended Data Figure 2:**
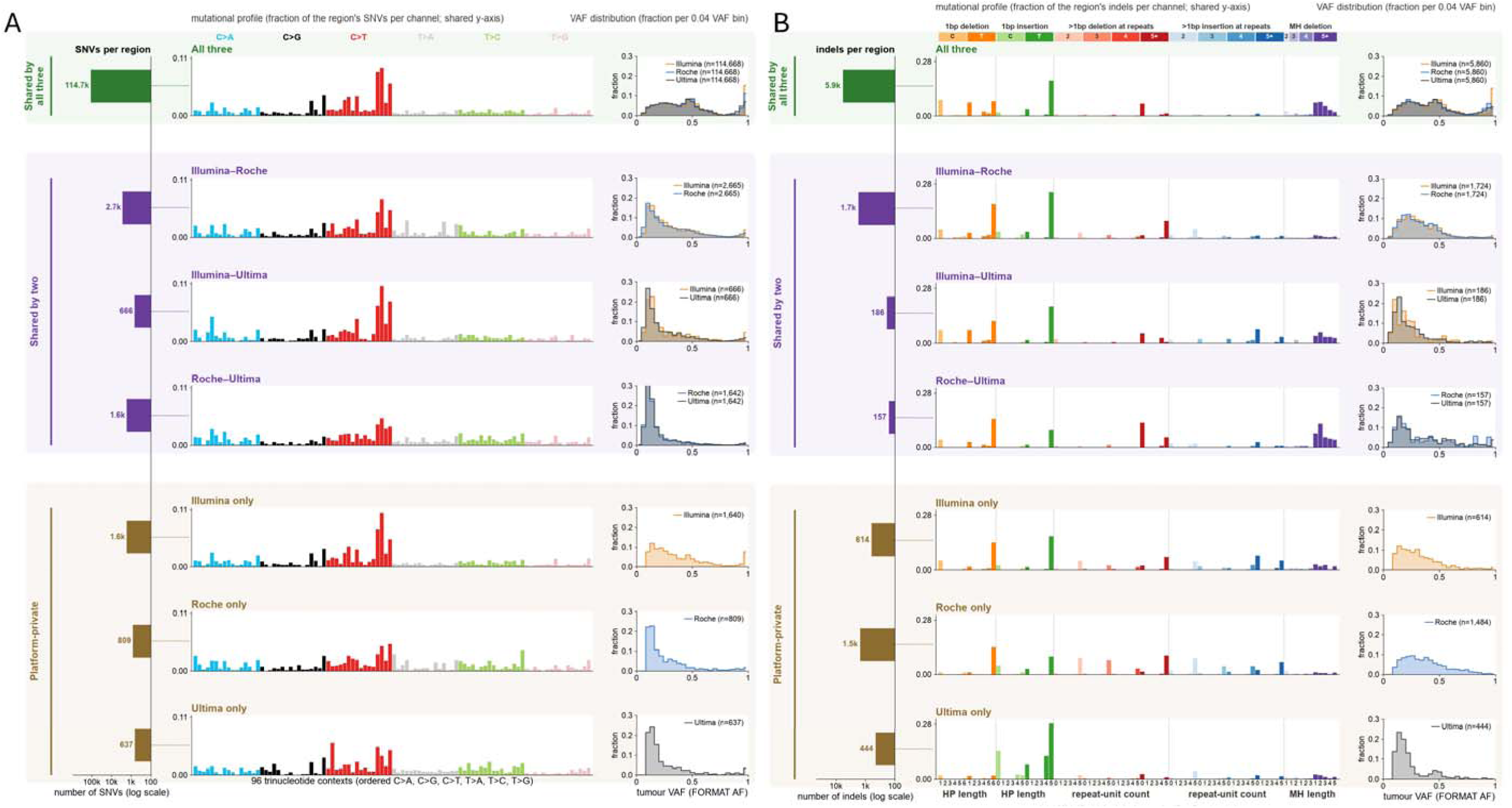
**a)** SNV and **b)** indel mutational spectrum and variant allele frequency analysis for common (identified by all three platforms, green), shared (identified by two out of three platforms, purple) and private somatic small variant calls (brown). Bar graphs on the left indicate the number of variants per category (log scale). Only variants with VAF ≥10% were considered in this analysis. HP = homopolymer, MH = microhomology.

To quantify accuracy against an orthogonal ground truth, we benchmarked oncoanalyser on HG008, a cell line never used to optimize the tools, using the Genome in a Bottle matched tumour–normal truth set^59^. For SNVs, oncoanalyser achieved recall and precision of 97.7–99.6% on all three platforms, comparable to DRAGEN on the same Illumina data (Table 2). For indels, oncoanalyser outperformed DRAGEN on Illumina data, recovering 88.7% versus 68.4% of truth variants at similar precision (98.0% versus 97.2%; F1 0.93 versus 0.80), with a similar advantage genome-wide (recall 66.1% versus 46.7%; Supplementary Table 1). This difference was concentrated in somatic indels within 50 bp of a germline variant; after excluding these, both pipelines performed similarly (indel F1 0.98 versus 0.99; Supplementary Table 1). Across platforms, indel performance mirrored the error profile of each sequencing chemistry: F1 was 0.93 for Illumina and 0.88 for Roche, but 0.49 for Ultima Genomics, whose flow-based chemistry is prone to lower indel performance in long homopolymers. Redux recalibration and conservative filtering kept indel precision at 66–98% but could not fully restore sensitivity; outside long homopolymers (applying the Ultima high-confidence regions instead of the GIAB high-confidence definition), the Ultima indel F1 was 0.83 (Supplementary Table 1). For all platforms, indel recall was lower genome-wide than in high-confidence regions, reflecting the difficulty of indel calling in repetitive sequences. The Illumina HG008 data was generated without PCR, whereas the other libraries included an amplification step, which is often unavoidable for clinical biopsies; PCR amplification of Illumina libraries substantially affected raw base qualities and indel error rates but had very limited impact on variant calls (Extended Data Fig. 3). Circos^60^ plots of all somatic variant classes were highly similar across platforms (Extended Data Fig. 4), indicating consistent copy-number and structural-variant calling.

**Table 2:** Truth set (NIST HG008) performance.

| **Type** | **Gold set\*** | **Technology<sup>\$</sup>** | **Pipeline** | **TP<sup>#</sup>** | **FP<sup>#</sup>** | **FN<sup>#</sup>** | **Recall** | **Precision** | **F1** |
|---|---|---|---|---|---|---|---|---|---|
| SNV<sup>%</sup> | 7,844 | Illumina | oncoanalyser | 7,756 | 33 | 88 | 98.88% | 99.58% | 0.9923 |
|  |  | Illumina | DRAGEN<sup>&</sup> | 7,773 | 123 | 71 | 99.09% | 98.44% | 0.9877 |
|  |  | Roche | oncoanalyser | 7,732 | 59 | 112 | 98.57% | 99.24% | 0.9891 |
|  |  | Ultima | oncoanalyser | 7,665 | 157 | 179 | 97.72% | 97.99% | 0.9786 |
| Indel | 3,966 | Illumina | oncoanalyser | 3,519 | 71 | 447 | 88.73% | 98.02% | 0.9314 |
|  |  | Illumina | DRAGEN | 2,711 | 77 | 1,255 | 68.36% | 97.24% | 0.8028 |
|  |  | Roche | oncoanalyser | 3,265 | 206 | 701 | 82.32% | 94.07% | 0.8780 |
|  |  | Ultima | oncoanalyser | 1,528 | 791 | 2,438 | 38.53% | 65.89% | 0.4862 |
| Total | 11,810 | Illumina | oncoanalyser | 11,275 | 104 | 535 | 95.47% | 99.09% | 0.9724 |
|  |  | Illumina | DRAGEN | 10,484 | 200 | 1,326 | 88.77% | 98.13% | 0.9322 |
|  |  | Roche | oncoanalyser | 10,997 | 265 | 813 | 93.12% | 97.65% | 0.9533 |
|  |  | Ultima | oncoanalyser | 9,193 | 948 | 2,617 | 77.84% | 90.65% | 0.8376 |

*\* Number of NIST HG008 golden truth variants (v0.3) in the GIAB high-confidence part of the genome (2.43 Gbp, ~78.8% of hg38 genome). Genome-wide, Ultima high-confidence, and no-germline interference-filtered numbers are provided in Supplementary Table 1.*
*<sup>\$</sup> Datasets were downsampled to ~30× and ~90× deduplicated coverage for normal and tumour, respectively (for Roche this is based on duplex bases only). Non-downsampled input results are shown in Supplementary Table 2. Illumina data was downloaded from NIST and was generated using a PCR-free protocol and sequenced on Illumina Novaseq 6000. Comparison data for PCR (in house generated) versus PCR-free Illumina data is provided in Extended Data Fig. 3. Roche data was generated on the AXELIOS 1 system and the Ultima Genomics data on the UG100 platform using Solaris I chemistry.*
*<sup>#</sup> TP, true positive count; FP, false positive count; FN, false negative count.*
*<sup>%</sup> Sage natively phases nearby somatic calls into multi-nucleotide variants (MNVs) but MNVs are not defined in the truth set. Therefore, oncoanalyser MNVs were split into multiple SNVs to enable comparison.*
<sup>&</sup> *DRAGEN v4.5.4 using default parameters.*

**Supplementary Table 1:**
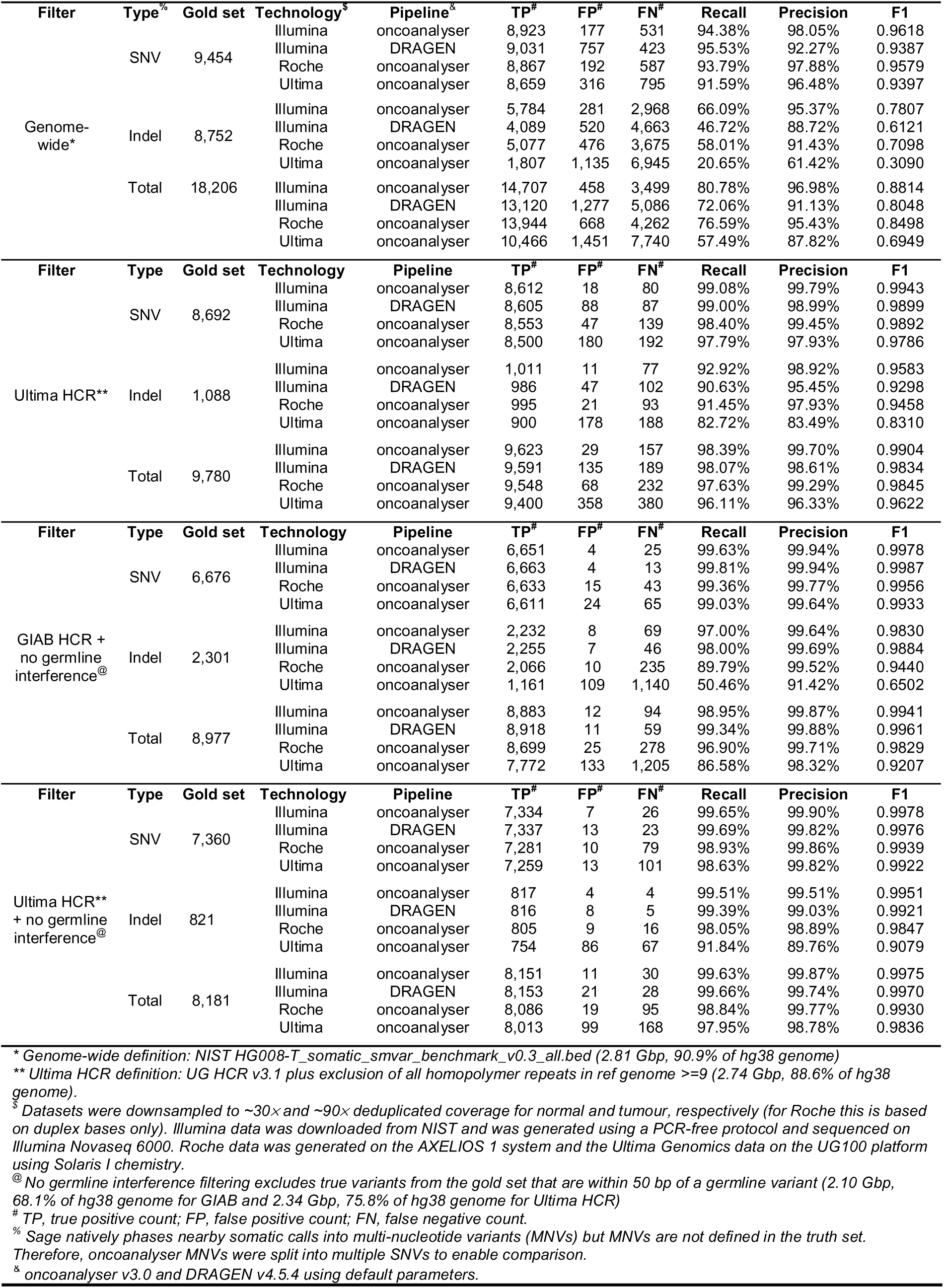
Genome-wide, Ultima High Confidence, and with germline interference filtering truth set (NIST HG008) performance.

**Supplementary Table 2:** Truth set (NIST HG008) performance without down-sampling to similar coverage.

| **Type** | **Gold set\*** | **Technology<sup>\$</sup>** | **Coverage (T/N)<sup>^</sup>** | **Pipeline** | **TP<sup>#</sup>** | **FP<sup>#</sup>** | **FN<sup>#</sup>** | **Recall** | **Precision** | **F1** |
|---|---|---|---|---|---|---|---|---|---|---|
| SNV<sup>%</sup> | 7,844 | Illumina | 113/101 | oncoanalyser | 7,772 | 6 | 72 | 99.08% | 99.92% | 0.9950 |
|  |  | Illumina | 113/101 | DRAGEN<sup>&</sup> | 7,768 | 39 | 76 | 99.03% | 99.50% | 0.9927 |
|  |  | Roche | 112/42 | oncoanalyser | 7,747 | 38 | 97 | 98.76% | 99.51% | 0.9914 |
|  |  | Ultima | 91/32 | oncoanalyser | 7,668 | 153 | 176 | 97.76% | 98.04% | 0.9790 |
| Indel | 3,966 | Illumina | 113/101 | oncoanalyser | 3,619 | 65 | 347 | 91.25% | 98.24% | 0.9461 |
|  |  | Illumina | 113/101 | DRAGEN | 2,711 | 49 | 1,255 | 68.36% | 98.22% | 0.8061 |
|  |  | Roche | 112/42 | oncoanalyser | 3,370 | 113 | 596 | 84.97% | 96.76% | 0.9048 |
|  |  | Ultima | 91/32 | oncoanalyser | 1,527 | 769 | 2,439 | 38.50% | 66.51% | 0.4877 |
| Total | 11,810 | Illumina | 113/101 | oncoanalyser | 11,391 | 71 | 419 | 96.45% | 99.38% | 0.9789 |
|  |  | Illumina | 113/101 | DRAGEN | 10,479 | 88 | 1,331 | 88.73% | 99.17% | 0.9366 |
|  |  | Roche | 112/42 | oncoanalyser | 11,117 | 151 | 693 | 94.13% | 98.66% | 0.9634 |
|  |  | Ultima | 91/32 | oncoanalyser | 9,195 | 922 | 2,615 | 77.86% | 90.89% | 0.8387 |

*\* Number of variants in the GIAB high-confidence part of the genome (2.43 Gbp, ~78.8% of hg38 genome).*
*<sup>\$</sup> Illumina data was downloaded from NIST and was generated using a PCR-free protocol and sequenced on Illumina Novaseq 6000. Roche data was generated on the AXELIOS 1 system and the Ultima Genomics data on the UG100 platform using Solaris I chemistry.*
*<sup>#</sup> TP, true positive count; FP, false positive count; FN, false negative count.*
*<sup>%</sup> Sage natively phases nearby somatic calls into multi-nucleotide variants (MNVs) but MNVs are not defined in the truth set. Therefore, oncoanalyser MNVs were split into multiple SNVs to enable comparison.*
<sup>&</sup> DRAGEN v4.2.4 using default parameters, results downloaded from NIST.
<sup>^</sup> Genome-wide mean coverage from Bamtools output

**Extended Data Figure 3:**
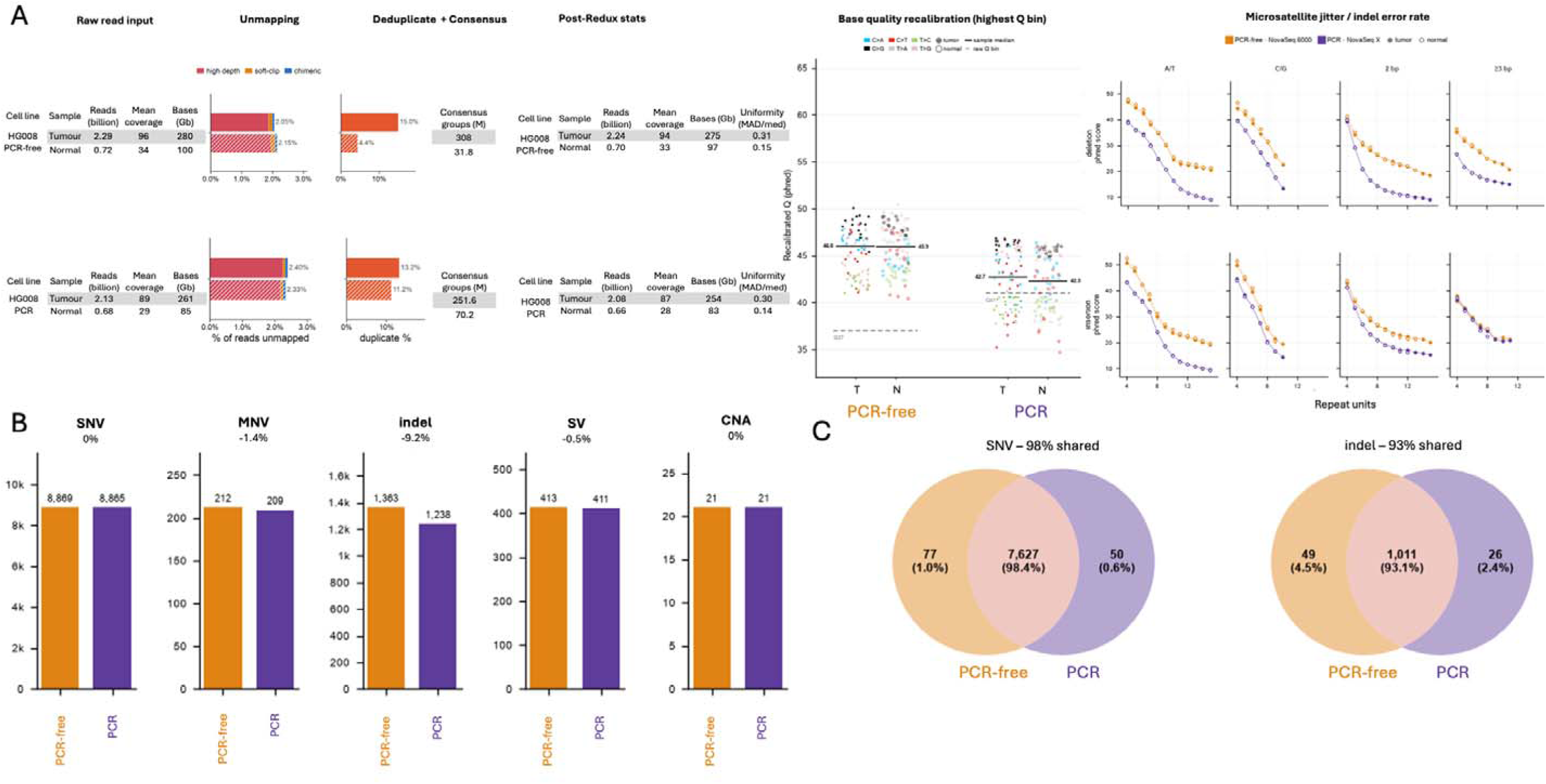
Comparison PCR-free (NIST, NovaSeq 6000) versus PCR-based (in-house generated NovaSeq X) library prep for HG008 on Illumina platform. **a)** Redux processing results, base recalibration and indel error rates for tumour and normal input samples. Please note that raw coverages differ slightly between conditions (PCR-free data was downloaded from NIST and down-sampled to ∼90×/30× for tumour/normal), **b)** variants called in each category, and **c)** shared and private small variant calls (in GIAB high-confidence regions, VAF ≥10%).

**Extended Data Figure 4:**
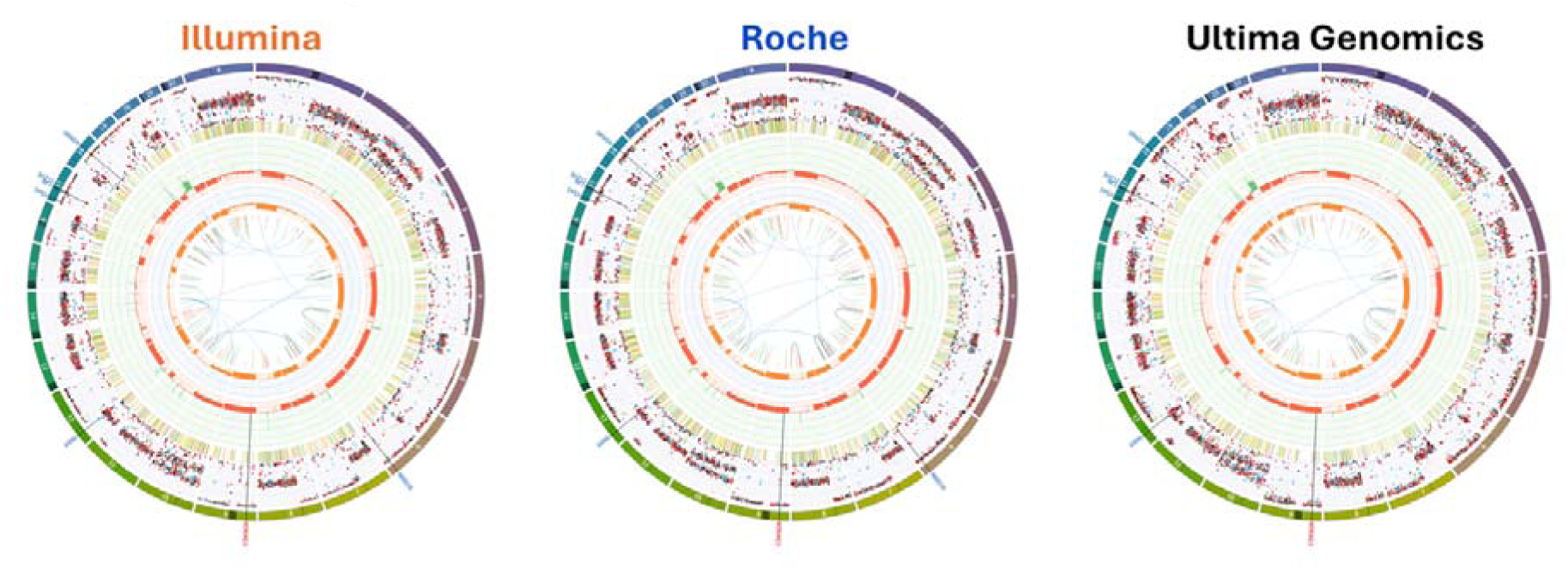
Circos visualisation (as included in the Orange pipeline output report) of all types of somatic variants in HG008 based on tumour–normal WGS data obtained using different sequencing platforms. The rings from outside to inside represent 1) reference genome chromosomes with cancer-related events highlighted, 2) SNVs colourised by transition/transversion type and position indicating the tumour-adjusted variant allele frequency, 3) indels colourised by variant type, 4) copy number with amplification above the line (=diploid) in green and deletions in red below the line, 5) minor allele copy number, and 6) structural variants, colourised by SV type.

### Performance on challenging input material and in tumour-only mode

Diagnostic laboratories frequently rely on archival formalin-fixed paraffin-embedded (FFPE) material and, increasingly, on tumour-only sequencing when no matched normal is available. To evaluate FFPE input, we analysed Illumina WGS of fresh-frozen (FF) and FFPE biopsies from two patients. FFPE input showed the expected higher noise and shorter fragments, reflected in higher unmapping and duplication rates (Extended Data Fig. 5a). Redux recalibration and Sage filtering largely suppressed FFPE artefacts: for H00005238, only 1% of FFPE small variant calls were absent from the FF sample (Extended Data Fig. 5b). SV and CNA calls were more sensitive to FFPE input, which generally produced more calls (Fig. 3a–c). Most other differences reflected the samples rather than FFPE processing. The H00005238 FFPE biopsy had a much lower tumour purity than the FF biopsy (20% versus 54%), and 29% of FF small variants were not called in FFPE; these had a lower VAF but some read support in the FFPE data (Extended Data Figs. 5c, d and 6) and would likely be recovered at higher sequencing depth. The lower purity likely also explains the *PTEN* deletion and four amplifications called only in FF (Fig. 3c). For H00006429, the biopsies were taken at different sites and time points, and each contained many private variants with strong read support (46% of FF variants were not called in FFPE and 44% of FFPE variants not in FF; Extended Data Figs. 5b, c and 6), consistent with extensive tumour heterogeneity, including a large subclone present only in FF (Extended Data Fig. 6). The *TSC2* disruption was likewise called only in FF. Key drivers were nevertheless detected in both FF and FFPE (*TP53*, *SMAD4* and *FANCM* for H00005238; *TP53*, *MED12*, *RB1* and *BRCA2* for H00006429; Fig. 3c).

**Figure 3:**
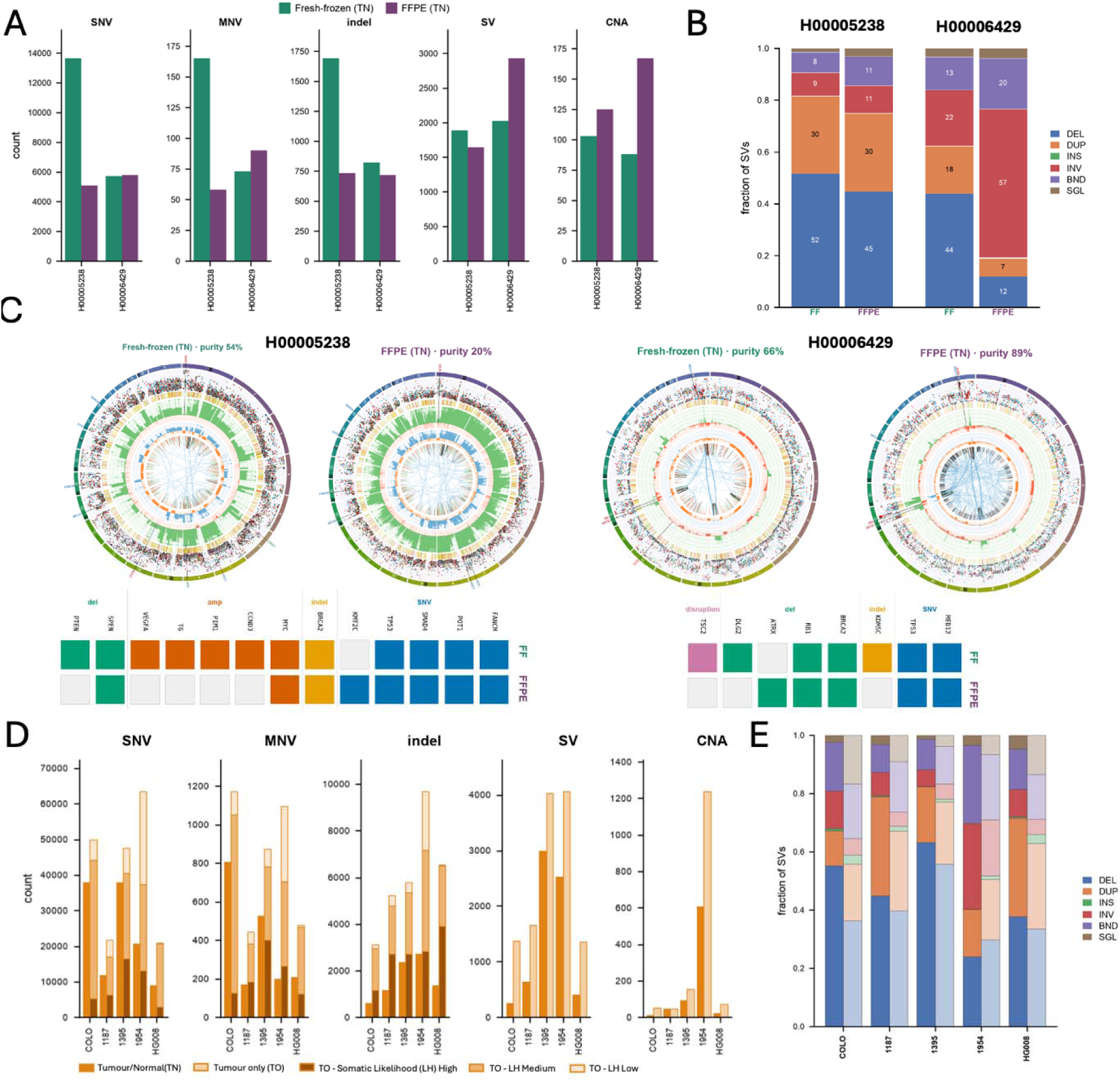
FFPE **a), b),** and **c)** and tumour-only **d)** and **e)** WGS oncoanalyser analyses versus fresh-frozen (FF) WGS. **a)** Somatic variant counts, **b)** structural-variant class composition and **c)** circos plots of all somatic variant classes and inferred tumour purity for matched fresh-frozen and FFPE samples from a metastatic breast cancer (H00005238) and a soft-tissue leiomyosarcoma (H00006429); driver-gene status is shown below the circos plots. Tumour sequencing used Illumina NovaSeq 6000 on separate FF and FFPE biopsies, with the same normal WGS data used for both analyses. Sample-processing details and qualitative analyses of shared and private variants are provided in Extended Data Fig. 5 and 6. The reference cell lines processed by oncoanalyser in paired tumour–normal versus tumour-only mode: **d)** somatic variant counts by class with tumour-only SNV, MNV and indel calls split by low, medium and high somatic likelihood annotation as provided by oncoanalyser. **e)** structural-variant class composition (full colour, tumour–normal; light tint, tumour-only).

**Extended Data Figure 5:**
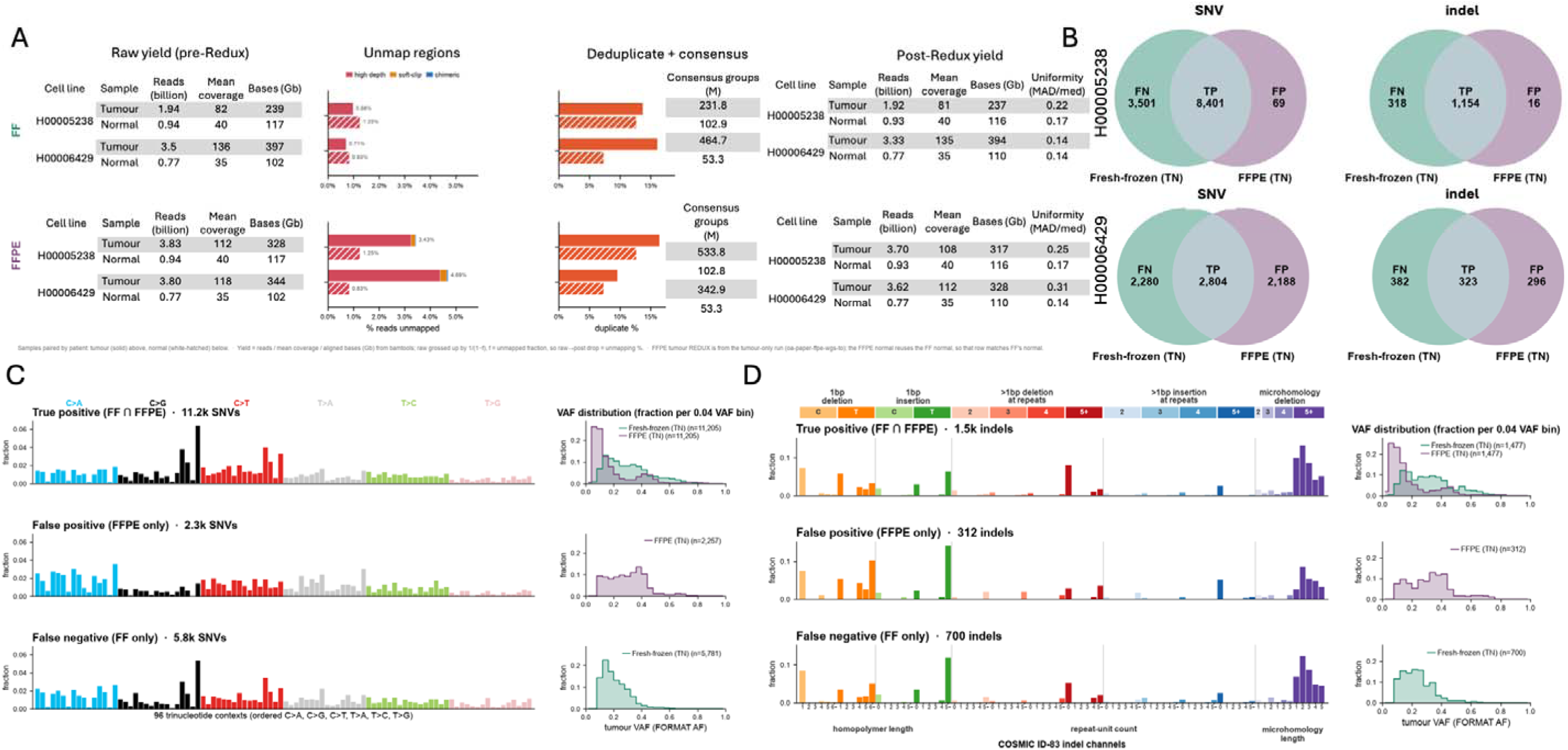
**a)** Redux processing details for fresh frozen (FF) and formalin-fixed paraffin-embedded input material for two patients. **b)** Overlap of somatic SNV and INDEL variants, and **c)** SNV and **d)** indel mutational spectrum and variant allele frequency analysis for shared, false positive (FFPE only) and false negative (FF only) variants. Analyses for panels **b)**, **c)**, and **d)** were restricted to variants with a VAF ≥10% in GIAB high-confidence regions of the genome in any of the samples.

**Extended Data Figure 6:**
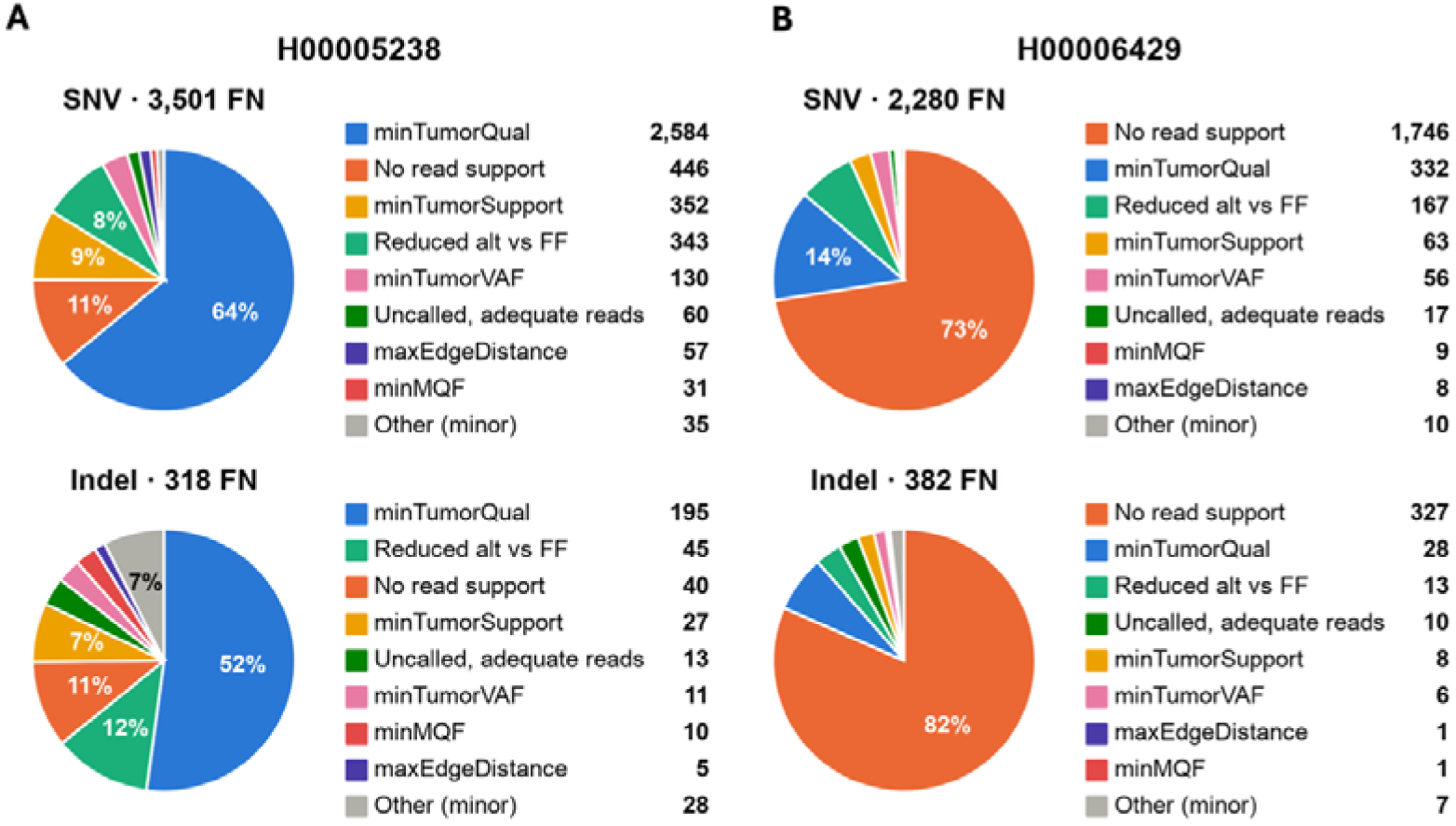
Sage filtering characteristics for false negative SNVs (top panel) and indels (bottom panel) in GIAB high-confidence region in a) H00005238 and b) H00006429 patient FFPE samples. Paired fresh-frozen (FF) was used as the truth set and both FF and FPPE samples were analysed in tumour–normal mode with the same normal. As each genomic position can have multiple variant calling quality tags assigned, the total number of quality tags do not add up to the total number of false negatives. Richness of annotation flags provided in oncoanalyser output enables insights and interpretation of sample comparison results. The H00005238 FFPE sample has a tumour purity of only 20%, versus 54% for the FF sample. This explains the relatively large number of false negatives with some read support (blue and green categories), but insufficient to reach the variant calling threshold. Lowering this threshold would reduce false negatives but also increase false positives, highlighting tumour purity differences as the main source of discrepancies. The H00006429 FF sample contains a large subclone that is not present in the FFPE sample, explaining the large number of false negatives without any read support in the FFPE data (orange category) pinpointing sample heterogeneity as the main source of discrepancies.

Without a matched normal, Cobalt, Amber, Sage, Esvee and Purple automatically run in tumour-only mode. Panels of normals (for small and structural variants) and population frequencies (e.g. gnomAD) are then used to filter likely germline variants and common platform-specific artefacts, and small variants are annotated with high, medium or low somatic likelihood. Running the five reference cell lines in both modes showed the expected trade-off of omitting a matched normal. Sensitivity was essentially unchanged: tumour-only call sets recovered 99.59% of tumour–normal SNVs and 99.98% of indels (Extended Data Fig. 7a). However, rare germline variants absent from population databases and residual artefacts were also called, accounting for 43% of tumour-only SNVs and 73% of indels (Fig. 3d and Extended Data Fig. 7a). These raised TMB and TML, moving TMB above the 10 mutations per Mb threshold in two of five cell lines, and tumour-only mode also called more SVs (Fig. 3d, e and Extended Data Fig. 8b). Purity and most driver-gene calls were concordant between modes. Ploidy estimates were higher in tumour-only mode, most markedly for HCC1187 and HCC1395, whose matched normal cell lines carry germline copy-number changes (Extended Data Fig. 8b; Supplementary Note). Remaining driver differences reflected germline drivers that cannot be distinguished from somatic events, LOH that cannot be resolved without a normal, and these germline copy-number changes (Extended Data Fig. 8c). HRD classification is not available in tumour-only mode. Cell lines are a worst case for tumour-only analysis: at ∼100% purity, clonal somatic and heterozygous germline variants in diploid regions have the same VAF, which limits somatic likelihood annotation (Fig. 3d), and purity fitting required a restricted search range (Supplementary Note). Similar patterns were observed for Ultima Genomics and Roche data (Extended Data Fig. 7b). Tumour-only analysis is therefore suited to somatic variant detection when no matched normal can be obtained, provided the higher germline background is considered when interpreting variant lists and mutational burden.

**Extended Data Figure 7:**
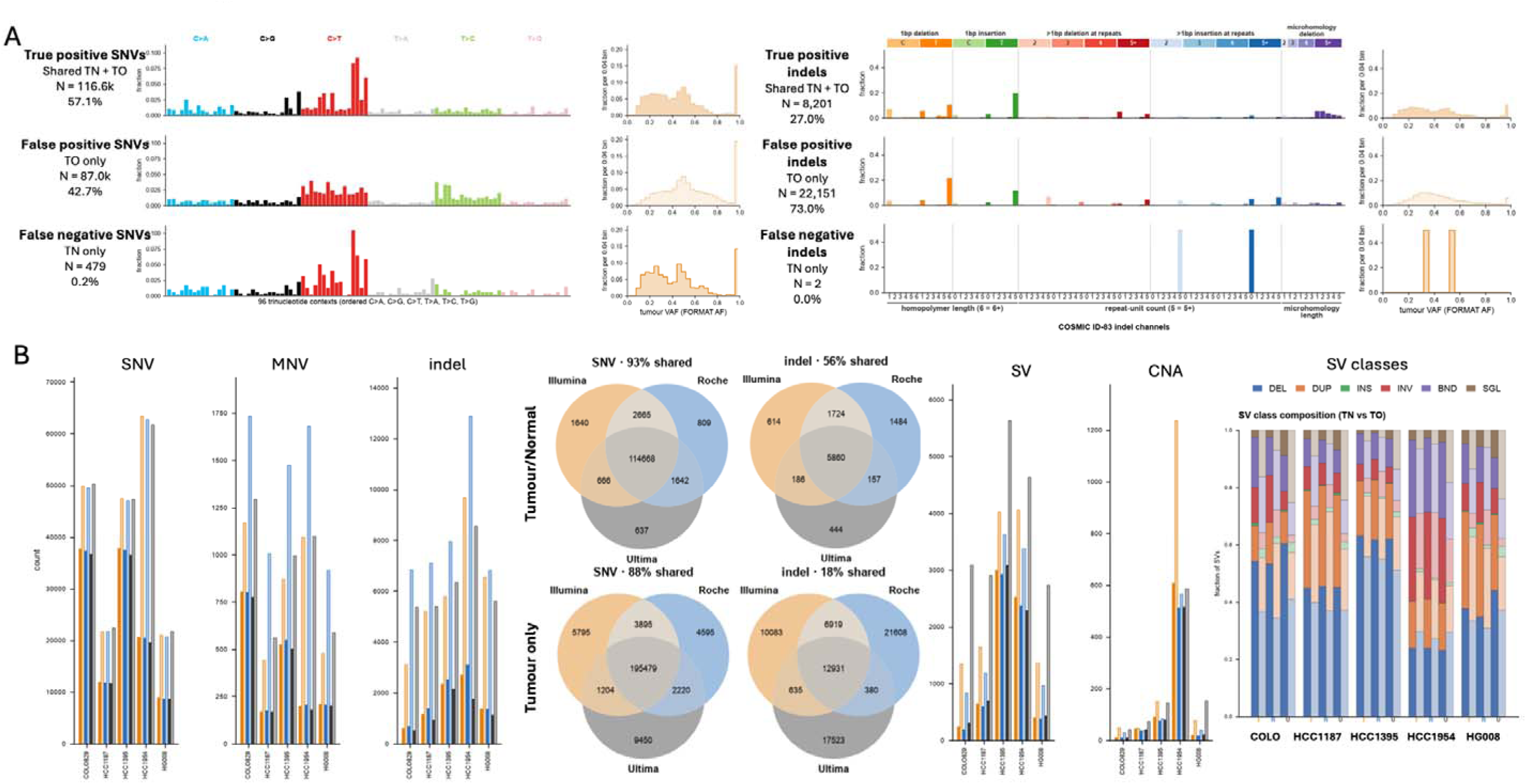
**a)** Overlap of SNV and indels (aggregated results from 5 cell lines, VAF ≥10%) processed as tumour–normal (TN) versus tumour-only (TO). SNV and indel spectra and variant allele frequencies are provided for the shared and private variants. **b)** Platform-specific quantitative and qualitative tumour–normal versus tumour-only analyses for small and structural variants. (Orange = Illumina, Blue = Roche, Black = Ultima Genomics; solid colours = tumour–normal, light colours = tumour-only).

**Extended Data Figure 8:**
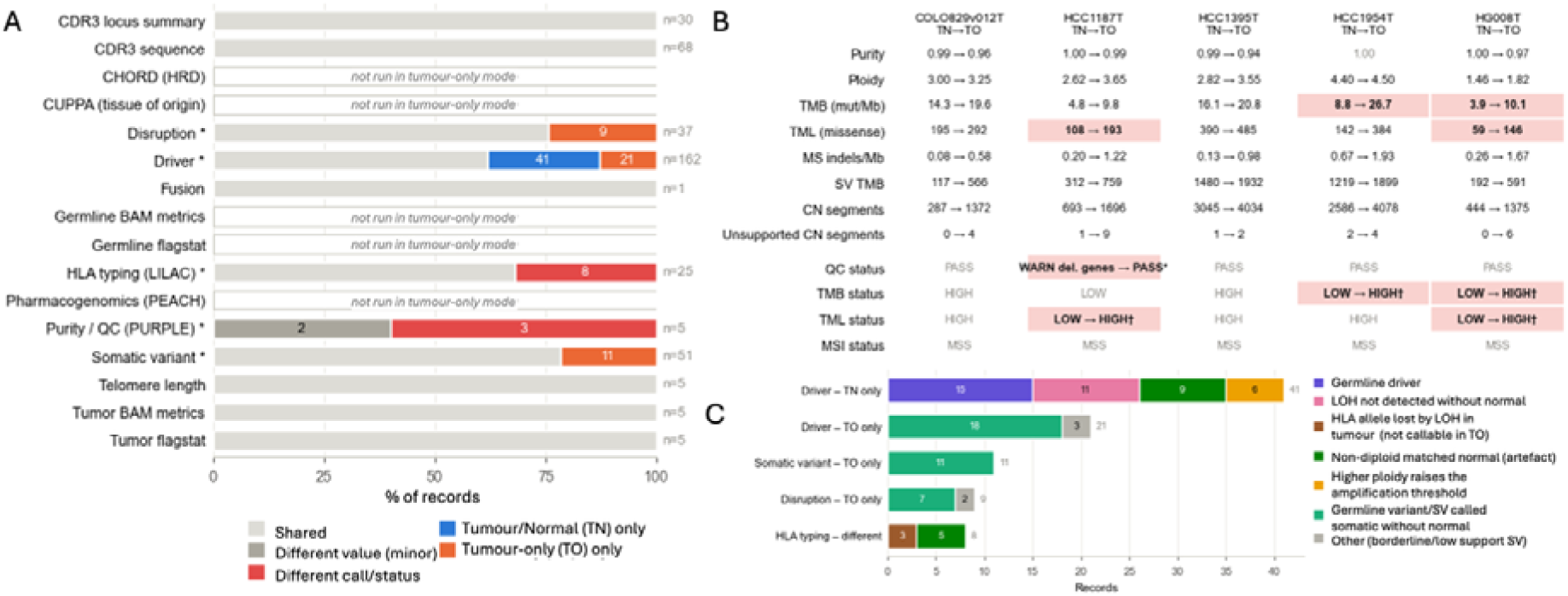
Overview of (clinical) reporting consequences for tumour–normal (TN) versus tumour-only (TO). **a)** Aggregate pipeline output comparison results for 5 cell lines (Illumina WGS data) using the Compar tool (not part of oncoanalyser; https://github.com/hartwigmedical/hmftools/tree/master/compar). The number of observations per category are depicted on the right. Discrepancies between TN vs TO are highlighted. **b)** Details of key tumour characteristics as determined by Purple for TO versus TN. Status flips are highlighted. Thresholds used for TMB, TML and MSI are 10 mut/Mb, 140 missense mutations, and 4 microsatellite indels/Mb, respectively. The WARN del. genes flag was caused by extra germline copies of chr11, 13, and 14 in this cell line (See Supplementary Note). In general, TMB/TML values are increased in TO compared to TN due to germline variants missing from gnomAD increasing the number of called somatic variants in TO. **c)** Root cause analysis of key differences. TN-specific calls mainly include germline drivers missed in TO and false negatives in TO due to missed LOH events. TO-specific calls mainly involve germline variants called as somatic variants. Large scale germline copy-number changes in the matched normal cell lines (rare in patients; Supplementary Note) contribute to artefacts in TN (dark green).

### Application to targeted sequencing

The tools also handle targeted sequencing data, including exomes and comprehensive gene panels (Fig. 4). Compared with matched WGS, panel analysis recovered 112 of 116 truth SNVs/MNVs and all indels across four cell lines (Fig. 4a, b), and 18 of 19 SNVs and 2 of 3 indels in two patient samples. As expected for tumour-only calling, false positives were frequent, making up to 78% of calls in the patient samples. Nearly all were residual germline variants: 135 of 138 SNV/MNV false positives (98%) and 5 of 6 indel false positives (83%) had germline support in the normal WGS. Somatic likelihood annotation separated these well in patient samples, where all true positives were annotated as high somatic likelihood, but not in cell lines, where at 100% purity monoallelic somatic variants in diploid regions have the same VAF as heterozygous germline variants (Fig. 4c). All truth variants with high or medium driver likelihood were recovered. Some false positives were also annotated as high or medium likelihood drivers, reflecting limitations of tumour-only panel analysis and of variant-level driver annotation rather than of the pipeline (Fig. 4d).

Together, these analyses show that oncoanalyser supports all of these sequencing platforms, input materials, analysis modes and assay types. Remaining differences largely reflect known limitations of the input data, such as FFPE damage, low tumour purity, the absence of a matched normal, the limited footprint of panels and platform-specific error profiles, which the software mitigates but cannot fully remove. Beyond standard variant classes, the toolset includes modules for genomic features that generic callers miss or cannot interpret, described below.

**Figure 4:**
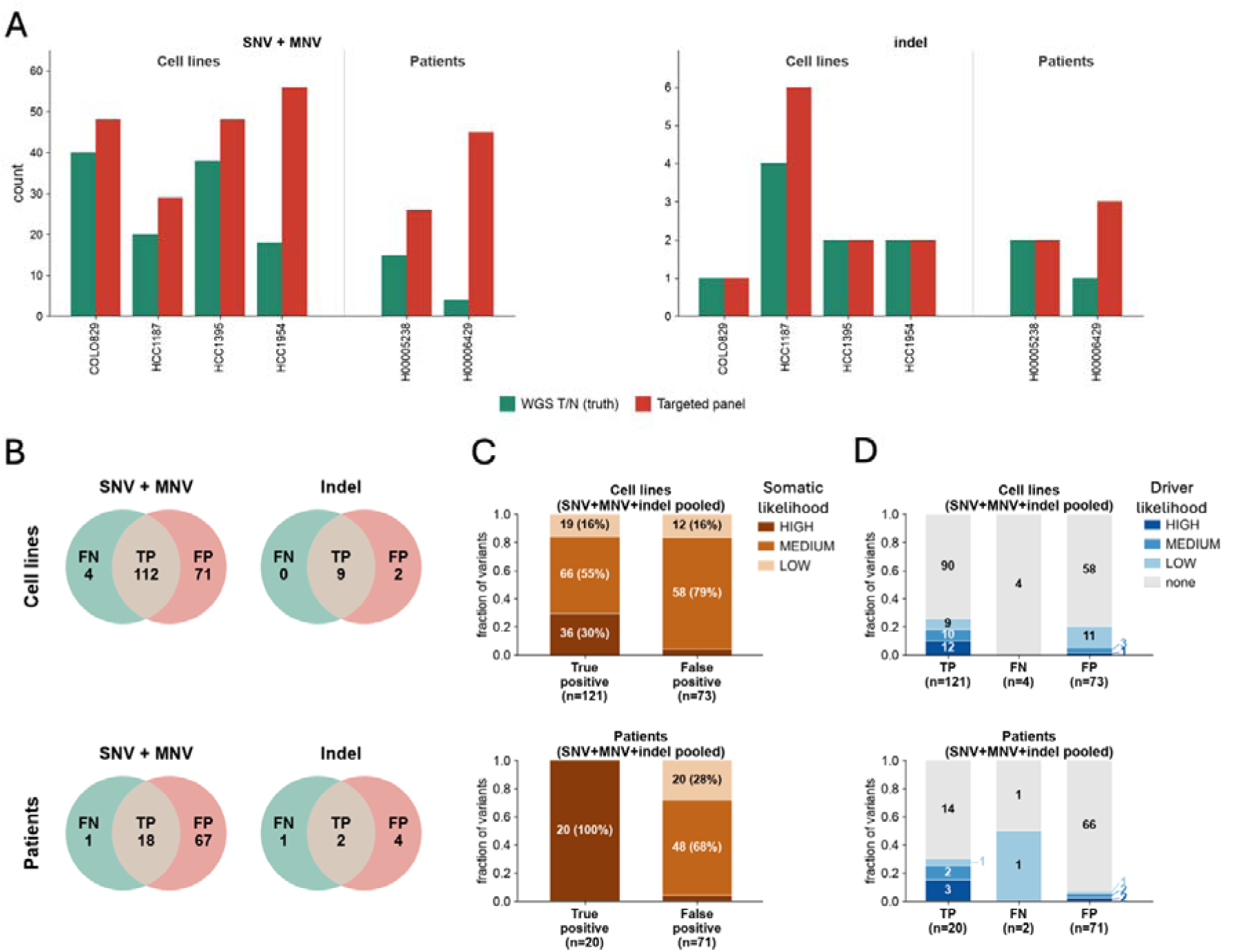
Oncoanalyser results for targeted sequencing. Variant burden and recovery for large panel data (∼750 genes) benchmarked against matched WGS as truth (VAF ≥10% within the capture footprint), across four cell lines and two patient samples. **a)** Count and **b)** overlap of small variants and indels in cell line and patient samples. **c)** Split of true- and false-positive panel-based variants by somatic likelihood classification as provided by the analysis pipeline. **d)** Cancer driver likelihood annotation results as provided by the oncoanalyser pipeline for true-positive, false-negative, and false-positive panel small variant calls.

### Rearrangements in specialized genomic contexts

Some rearrangements occur in loci too repetitive or too extensively rearranged for genome-wide SV calling, most notably the programmed V(D)J recombination of immunoglobulin (IG) and T-cell receptor (TCR) loci. **Cider** resolves IG and TCR rearrangements and somatic hypermutation from WGS or targeted data, optionally supported by RNA-seq. It reconstructs CDR3 sequences for all IG and TCR loci, including abundance estimates, incomplete rearrangements and IGK-KDE deletions, as well as microenvironment-derived clonotypes in solid tumours. In lymphoid malignancies, dominant CDR3 sequences can be used to track minimal residual disease, and IGHV clonality and hypermutation status guide treatment of chronic lymphocytic leukaemia^61^. In solid tumours, repertoire diversity and clonal expansion reflect immune infiltration (Extended Data Fig. 9a) and predict response to checkpoint inhibitors independently of TMB^53^. With sufficiently deep targeted sequencing, Cider supports full repertoire profiling.

**Teal** estimates telomere length from WGS data of germline, tumour-only or tumour–normal samples (Extended Data Fig. 9b). In tumour–normal analyses, it also identifies somatic telomeric rearrangements, such as breakpoints joining telomeric and non-telomeric sequence, which are hallmarks of telomere crisis and chromosomal instability.

### Viral presence

Oncogenic viruses contribute to tumourigenesis in multiple cancer types, including Epstein-Barr virus in nasopharyngeal carcinoma, human papillomavirus in cervical and head and neck cancers, hepatitis B virus in hepatocellular carcinoma and Merkel cell polyomavirus in rare skin cancers^62^. VIRUSBreakend detects virus genome presence, on which integrations are called via single breakends^41^. **Virusinterpreter** then filters and highlights clinically relevant findings in oncogenic viruses (Extended Data Fig. 9c).

### Cancer drivers

Distinguishing driver from passenger mutations is key to understanding tumour biology, drug development and treatment decisions, and typically involves multiple manual curation steps. Purple automates many of these steps, building a driver catalogue for each sample based on a customisable gene panel that specifies tumour suppressor or oncogene status and relevant event types (see oncoanalyser documentation^63^). Reportable amplifications (minimum exonic copy number >3× sample ploidy) and deletions (minimum exonic copy number <0.5) receive a driver likelihood of 1. For Pave-annotated point mutations in panel genes, hotspot and other high-confidence variants also receive a likelihood of 1, whereas for the remaining variants a Bayesian model combines cohort-level dN/dS rates^64^, variant type and the sample’s tumour mutational burden, with separate models for oncogenes and tumour suppressor genes. Purple also annotates each driver for clonality and biallelic status (no wild-type allele remaining). In tumour–normal analyses, germline pathogenicity is included in this interpretation; without a normal, each small variant receives a somatic likelihood based on its allele frequency.

**Extended Data Figure 9:**
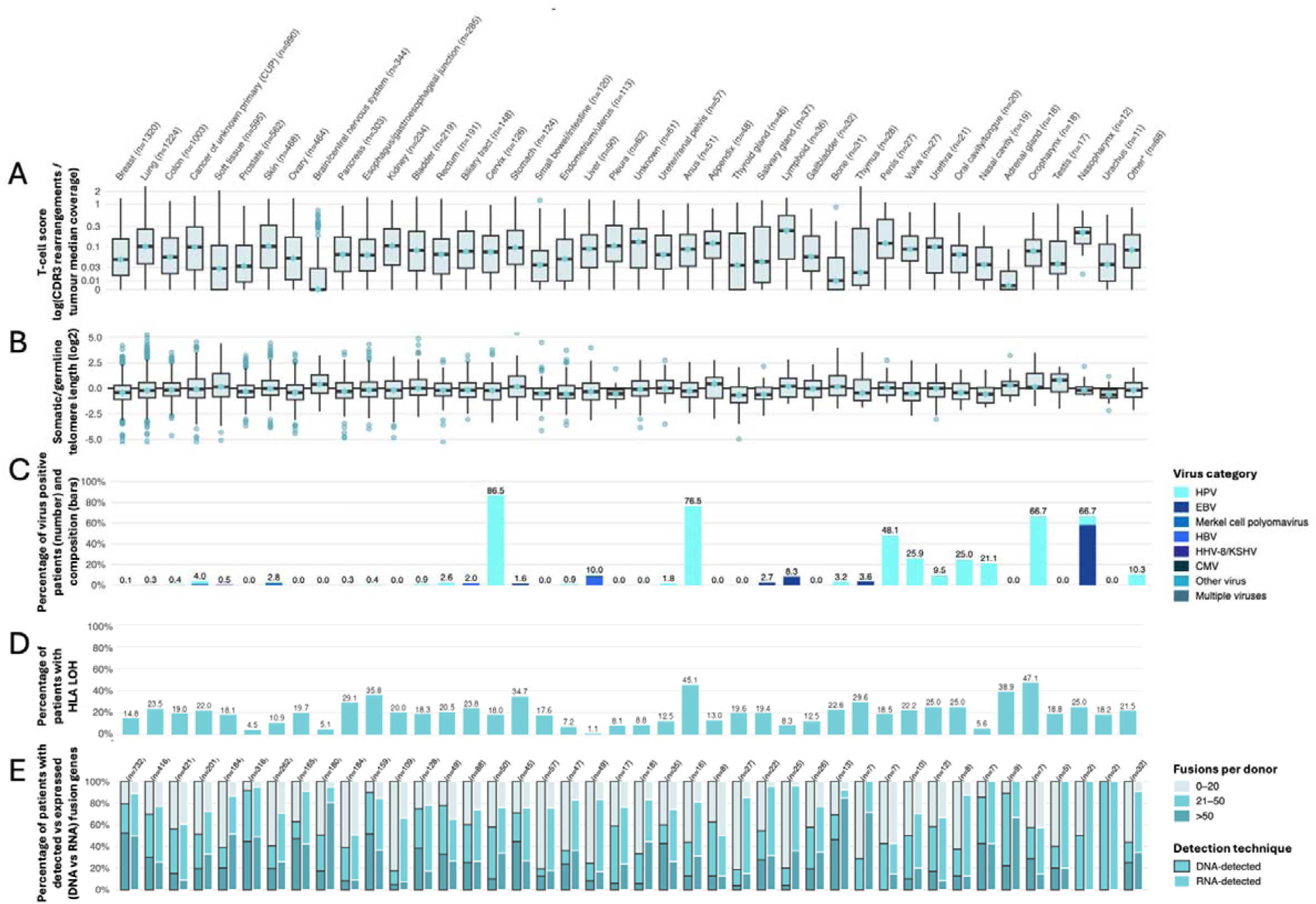
Genomic features as determined by oncoanalyser per tumour location. **a)** T-cell infiltration score (number of rearranged CDR3 loci per patient normalised for coverage) as determined by Cider (median with boxes representing the 25 and 75% quantiles). **b)** Telomere length change in tumour versus normal per patient (median with boxes representing the 25 and 75% quantiles) as determined by Teal. **c)** Percentage of virus-positive patients and virus type involved as determined by Virusinterpreter. **d)** Percentage of patients with loss of heterozygosity of HLA alleles as determined by Lilac with input from Purple. **e)** Percentage of patients with given number of fusion genes (first column as determined by Linx) and expressed fusion genes (second column as determined by Isofox). The ‘Other’ tumour location group includes tumour locations with <10 patients in the Hartwig database.

### Complex biomarkers and genome-wide features

Genome-wide features complement driver mutations with orthogonal, clinically relevant information. Tumour mutational burden (TMB), the number of somatic small variants per megabase, is an FDA-approved biomarker for immune checkpoint inhibitor response at ≥10 mutations per Mb^65^. Unlike panel-based estimates^66,67^, paired tumour–normal WGS quantifies TMB directly, without ancestry-related germline leakage^68^. Purple computes TMB for WGS and estimates it for targeted data from mutation counts relative to panel size.

Mismatch repair deficiency (dMMR/MSI) and HRD are pan-cancer biomarkers of response to immunotherapy and to platinum or PARP inhibitor therapy, respectively^69,70^. Purple determines MSI status from the density of small indels in microsatellites, analogous to MSIsensor^71^; in targeted mode, it uses the read error rate at on- and off-target microsatellites with at least 20 reads. HRD status is inferred by **Chord**^52^, a pan-cancer random forest classifier similar to HRDetect^72^ that uses features from Sage, Esvee and Purple.

Tissue of origin is predicted by **Cuppa**, a WGS-based classifier optionally enhanced by RNA-seq data^44,73^. Cuppa applies multinomial logistic regression to features from Purple, Linx, Virusinterpreter and Isofox, including somatic variant and expression profiles, driver status, mutational signatures, regional mutation density, viral presence and whole-genome duplication, which have previously been shown to discriminate tissue and tumour types^62,74–76^. Cuppa supports classification of cancers of unknown primary (CUP) and complements histopathological differential diagnosis of hard-to-classify tumours^44^.

**Sigs** fits 96-channel SNV profiles from Sage to a user-supplied signature matrix (e.g. COSMIC)^77^ by non-negative least squares to infer the mutational processes and exogenous exposures that shaped the tumour genome^78^.

### Germline information

Although the matched normal is primarily used to distinguish somatic from inherited variants^79^, it also reveals clinically relevant cancer predisposition and pharmacogenomic variants. Sage calls germline small variants in (configurable) panel genes, Esvee calls germline structural variants genome-wide, and Purple derives germline copy-number changes from Amber and Cobalt data and integrates all germline findings with somatic alterations. This joint interpretation identifies, for example, a pathogenic germline *BRCA1* or *BRCA2* variant combined with a somatic second hit (e.g. LOH) that causes homologous recombination deficiency.

Pharmacogenomic variants can guide dose adjustments to reduce toxicity; for example, *DPYD* and *UGT1A1* haplotypes inform dosing of 5-fluorouracil^80^ and irinotecan^81^, respectively. **Peach** identifies such haplotypes from Sage germline calls using user-provided annotation sets and reports their potential clinical implications.

### Immuno-oncology

HLA genotype and tumour-specific alterations of the HLA locus influence antigen presentation and immune recognition. HLA typing is therefore relevant not only for haematopoietic stem cell transplantation but also for predicting immunotherapy response, designing CAR-T therapies and developing personalized cancer vaccines. **Lilac** performs four-digit germline typing of *HLA class I* (*HLA-A*, *-B and -C*) and *HLA class II* by reanalysing reads at the HLA locus, detecting known and novel alleles^43^, and determines somatic mutations and LOH of HLA genes in the tumour (Extended Data Fig. 9d). **Neo** combines Lilac HLA types with somatic variants from Sage, Esvee, Linx and Purple to predict tumour-specific neoepitopes that can be presented by HLA, supported by Isofox expression data when available. Cider reconstructs T-cell and B-cell receptor repertoires enabling the characterisation of tumour immune infiltration through the quantification of T-cell and B-cell receptor diversity. Together, these tools support immunogenomic profiling for translational research and immunotherapy stratification.

### Transcriptomic Data Integration and Analysis

Tumour RNA-seq data are an optional input that complements genomic characterisation and supports interpretation of tumour-specific alterations. **Isofox**, the central transcriptomic tool, uses genome-based alignments to quantify spliced and unspliced transcript abundance and to detect novel splicing events (including non-canonical and circular RNAs), retained introns and gene fusions, including intergenic rearrangements.

RNA-seq data are also used by other tools: Sage quantifies expression of somatic variants, Linx validates fusions (Extended Data Fig. 9e), Lilac supports HLA typing, Neo prioritizes expressed neoepitopes, Cider supports immunoglobulin rearrangement detection, and Cuppa can use transcriptomic features for tissue-of-origin classification.

### Tumour-informed ctDNA quantification

**Wisp** estimates the tumour fraction (TF) in cell-free DNA from blood or other body fluids, guided by the biomarkers identified in a prior analysis of the same patient, typically of a tissue biopsy. While it builds on tissue-based WGS as input, it supports WGS and personalized targeted panels for downstream tumour-informed ctDNA assessment^58^ in minimal residual disease and treatment response monitoring. TF is estimated from somatic SNVs and, for WGS, independently from copy number alterations and LOH. The SNV estimate uses high-confidence clonal tissue variants, corrects allele frequencies for context-specific sequencing noise from Redux recalibration, analyses duplex fragments separately where available (e.g. Ultima ppmSeq), excludes outliers likely due to germline leakage or clonal haematopoiesis, and adjusts for subclonality because the biopsy may represent only a locally dominant clone. Wisp reports the TF with confidence bounds, a p-value for tumour presence and a limit of detection (LoD).

To test accuracy and sensitivity, we diluted COLO829 tumour DNA into matched normal DNA at expected TFs of 0%, 0.1%, 1%, 10% and 100% and sequenced each mixture to 32–40× on Illumina NovaSeq 6000 and Ultima Genomics UG100. SNV-based estimates followed the expected TF over three orders of magnitude (0.064%, 0.95%, 9.7% and 100% on Illumina and 0.076%, 1.1%, 11% and 97% on Ultima for 0.1%, 1%, 10% and 100%; Fig. 5a, c), with no tumour DNA detected at 0% and a per-sample SNV LoD of 0.003–0.005% (Fig. 5b). The LOH and copy-number methods provided independent estimates from 1% (0.53% and 0.88%) and 10% expected TF (7.3% and 9.6%), respectively (Fig. 5c).

**Figure 5:**
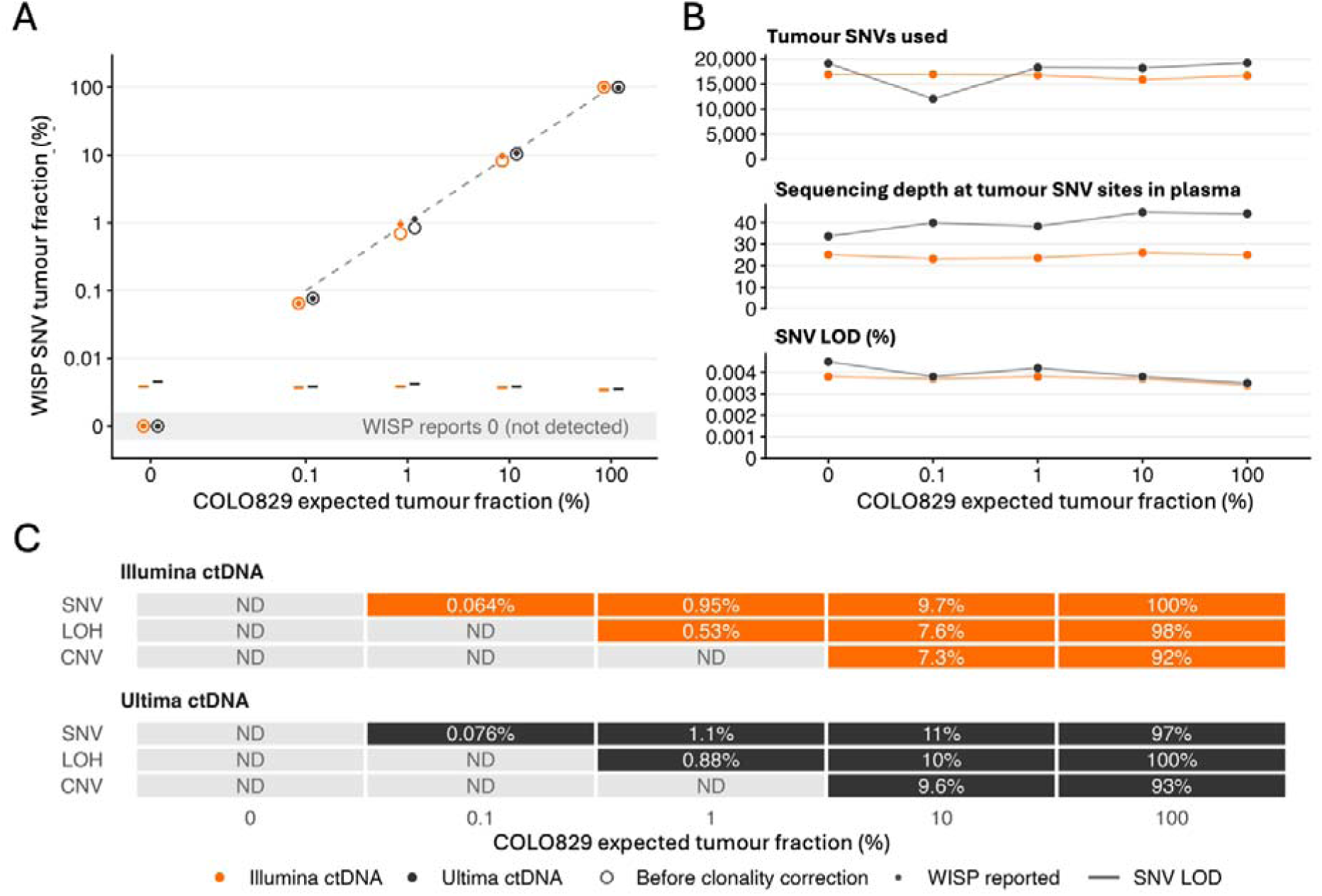
Tumour-informed Wisp analysis of a COLO829 titration series sequenced on Illumina and Ultima. **a)** Tumour-informed (Illumina) SNV-based tumour fraction estimated by Wisp (orange: Illumina ctDNA sequencing, black: Ultima ctDNA sequencing). Filled dots show the tumour fraction reported by Wisp; open circles show the estimate before clonality correction. Vertical bars show the confidence interval (98%), short horizontal dashes the per-sample SNV limit of detection (LOD), and the dashed line the expected tumour fraction. Samples without a significant signal above the LOD are reported by Wisp as 0 (grey). **b)** The parameters the SNV LOD is calculated from per sample: the number of high-confidence tumour-derived SNVs used by Wisp, the sequencing depth at tumour-informed SNV sites in plasma, and the resulting per sample LOD (orange: Illumina, black: Ultima). **c)** Tumour fraction estimated by each of Wisp’s three independent methods: SNV (tumour point mutations), LOH (allelic imbalance in regions with loss of heterozygosity) and CNV (copy-number changes). Coloured tiles give the estimated tumour fraction when the method detected tumour DNA; ND = not detected (below LOD).

### Quality Control and QC reporting

**Qsee** summarizes quality control (QC) across the pipeline. It collects metrics from Bamtools, Redux, Cobalt, Esvee and Purple, including coverage, fragment length, duplicate rate, GC bias, discordant fragments and platform-specific error profiles, as well as identifying driver genes in which variants may have been missed because of insufficient coverage. Metrics for each sample are visualised against distributions from a reference cohort, and metrics crossing WARN or FAIL thresholds are flagged. Qsee runs in tumour-only and targeted modes, and its thresholds can be adapted to local assay requirements.

Purple uses Amber BAF data to detect sample swaps between specimens from the same individual and cross-contamination, and Sage determines germline evidence for somatic variants to measure tumour-in-normal contamination (TINC), which Purple reports in its QC metrics. Sex is inferred from Amber and Cobalt data to detect discrepancies with clinical annotation, including Klinefelter syndrome (47,XXY or mosaic forms), observed in ∼0.2% of male cases^21^. Samples are also flagged when tumour-derived variation is insufficient or copy-number profiles are too noisy for confident calling. These Purple QC results are included in the Qsee report, and cohort-level metrics are summarized in MultiQC reports.

### Cancer reporting

**Orange** integrates the key outputs of all WiGiTS tools, including Qsee QC metrics, into a single PDF and JSON report for every sample (Supplementary Data 1 and 2 show COLO829 Illumina WGS tumour–normal examples). The report adapts to the analysis mode (tumour–normal or tumour-only, WGS or panel, DNA-only or DNA and RNA), and its content is configured through the driver gene panel. Orange is not a curated clinical patient report but is intended for researchers, clinical curation teams and molecular tumour boards who want to review all molecular characteristics of a tumour.

The summary page shows tumour purity, ploidy, fit method and QC status, a driver summary, a circos plot of all somatic events and genome-wide biomarkers (microsatellite status, tumour mutational burden and load, HR deficiency score, LOH proportion, number of SVs, whole-genome duplication, DPYD status and Cuppa tissue-of-origin prediction). Every somatic and germline driver is reported with its driver likelihood and supporting details, such as variant copy number and biallelic and clonal likelihoods (plus somatic likelihood in tumour-only mode). Orange also reports potentially relevant events below driver thresholds, such as hotspot or near-hotspot mutations outside the driver panel, subthreshold amplifications, and LOH of MMR or HR genes in MSI or HRD tumours. The somatic section further lists fusions, disruptions, viral integrations, arm-level copy number changes and, for WGS, mutational signatures, with Linx reconstructions of derived loci for structural variant drivers.

The germline section summarizes pathogenic small variants, deletions, disruptions and chromosomal aberrations (e.g. Klinefelter syndrome or trisomies) with their tumour status, and DPYD pharmacogenetic haplotypes. An immunology section lists HLA class I alleles with fragment support, tumour copy number and somatic mutations. Further sections show the individual Cuppa classifier results, DNA QC metrics relative to cohort distributions and the purity and ploidy fit.

When RNA data are available, DNA findings and HLA alleles are annotated with RNA fragment support, and an RNA section reports RNA QC, highly expressed genes (transcripts per million with percentile and fold change relative to the Hartwig pan-cancer transcriptome cohort), fusions detected only in RNA, and novel splice junctions corresponding to known pathogenic exon deletions or duplications, with junction type, fragment support, depth and cohort frequency.

### Research on cohorts

To illustrate oncoanalyser output at cohort scale, we developed an automated tool that summarizes the genomic, transcriptomic and clinical landscape of two contrasting cohorts in a single vignette, for example prostate cancer (650 patients) versus lung cancer (1,506 patients) (Extended Data Fig. 10), recovering known molecular hallmarks and differences between tumour types. Comparison vignettes for >100 cancer (sub)types are available at https://www.hartwigmedicalfoundation.org/en/data/vignettes/.

**Extended Data Figure 10:**
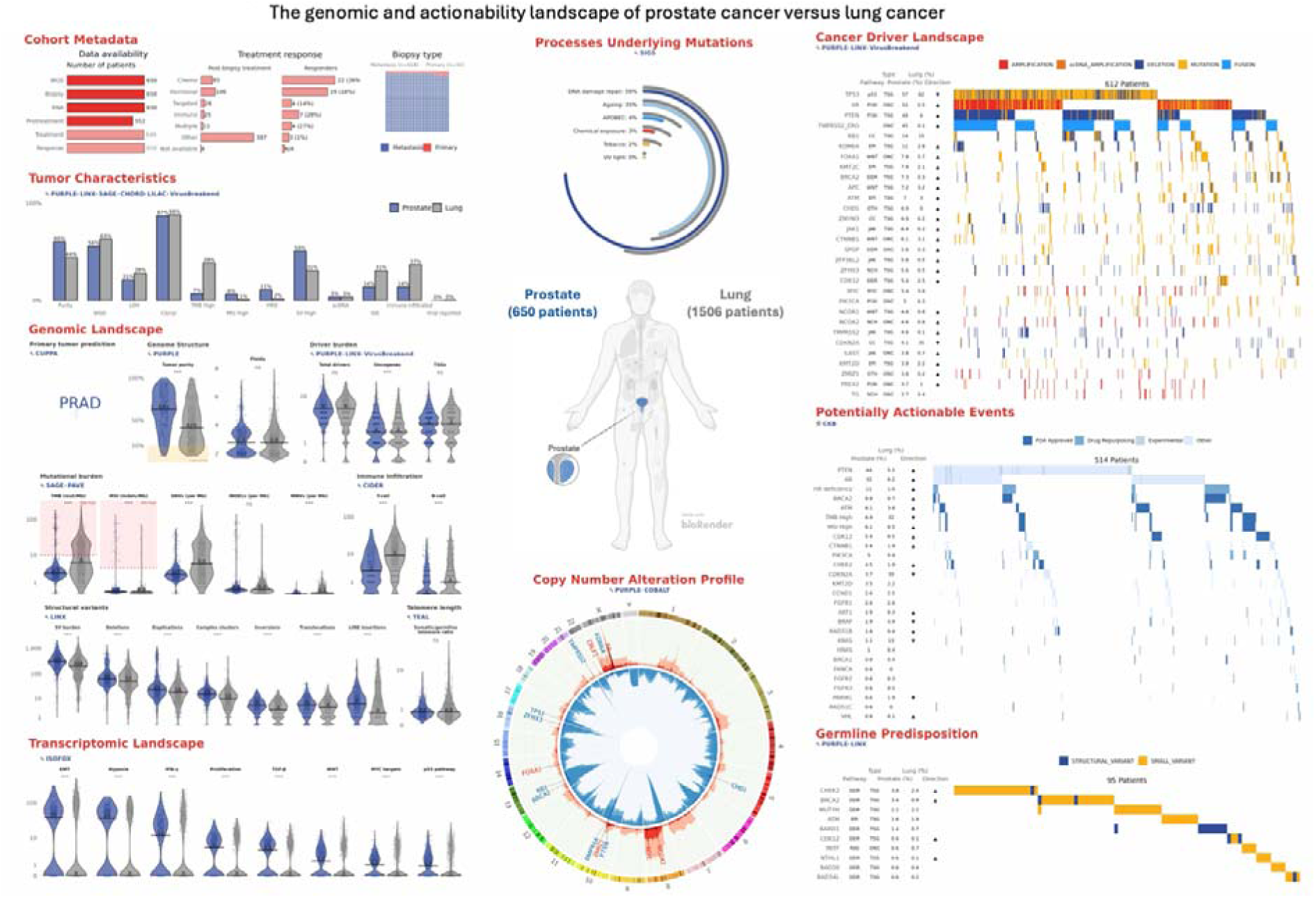
Cohort-level oncoanalyser output vignette. Automated single-page summary comparing two cohorts from the Hartwig metastatic database (∼9,000 patients); the prostate-cancer (650 patients) versus lung-cancer (1,506 patients) comparison is shown as an example. Tracks integrate cohort metadata and treatment response; tumour characteristics; the genomic landscape (driver-gene mutation, copy-number, disruption and fusion status from Purple, Linx, Sage and Chord, together with structural-variant and mutational-burden distributions); mutational processes and signatures; the genome-wide copy-number-alteration profile; the transcriptomic landscape (Isofox); tissue-of-origin prediction (Cuppa); germline predisposition; potentially actionable events. The centre panel was created in BioRender (Cuppen, E. (2026) https://BioRender.com/efdt1pw).

### Hardware-independent pipeline implementation

Individual WiGiTS tools can be run independently or in custom workflows, but their main strength lies in their interoperability. A detailed technical description of oncoanalyser, which implements the WiGiTS methods^38^ as a reproducible, portable Nextflow^82^ workflow, is given in ref. ^39^. The complete toolset is released as a curated, version-controlled pipeline in the nf-core ecosystem^83^, which can be deployed on public clouds (e.g. Google Cloud Platform, Amazon Web Services) and on-premises high-performance compute clusters. Memory and CPU settings can be tailored per environment to optimize run time and cost. Under internally optimized conditions balancing between costs and speed, runs starting from WGS CRAM files took 1.7–5.3 hours and cost €2.2– 7.6, depending on analysis mode, and large panels were processed in under one hour for less than €1 (Supplementary Table 3). Run time and cost vary with sequencing depth, genomic complexity and background noise.

**Supplementary Table 3:** Oncoanalyser typical run metrics*.

| **Run mode** | **Platform** | **Input (# replicates)** | **costs** | **Time** |
|---|---|---|---|---|
| **WGS T/N FF** | Illumina | FASTQ 85×/34× (1) | € 10.21 | 4.61 h |
| **WGS T/N FF** | Illumina | CRAM 109×/38× (1) | € 2.98 | 2.57 h |
| **WGS T/N FF** | Roche | CRAM 114×/43× (4) | € 3.32 | 2.84 h |
| **WGS T/N FF** | Ultima Genomics | CRAM 84×/33× (1) | € 4.11<sup>#</sup> | 3.03 h |
| **WGS T/N FFPE** | Illumina | CRAM 110×/41× (1) | € 7.63<sup>#</sup> | 5.32 h |
| **WGS T-only FF** | Illumina | CRAM 96× (5) | € 2.16 | 1.73 h |
| **WGS T-only FFPE** | Illumina | CRAM 110× (1) | € 7.58<sup>#</sup> | 5.29 h |
| **Panel T-only** | Illumina | CRAM 1,828× (6) | € 0.63 | 0.58 h |

*\* Oncoanalyser was run with optimized settings on a single Virtual Machine on the Google Cloud Platform (GCP spot VMs, benchmarked between June and October 2026) for representative sample(s) for each run mode and platform, except for tumour/normal analyses, for which a custom config split Redux cores 3:1 between tumour and normal. Running times (wall clock) and costs were collected from run log files. Pricings vary over time and run times can be impacted by machine availability, sample quality and sequencing depth. All runs were processed on n4d-standard-48 except the run that used FASTQ as input, which used n4d-standard-80.*
*<sup>#</sup>These samples were run in October 2026 when GCP spot pricings were increased (+33%).*

## Discussion

The WiGiTS tools natively handle data from different sequencing platforms and, when wrapped in the oncoanalyser pipeline, provide a scalable, cost- and time-effective end-to-end solution for tumour type-agnostic cancer research and precision medicine diagnostics. It runs in different modes depending on the available input (paired, tumour-only, whole genome, exome or panel).

Laboratories therefore need to install and maintain only a single integrated pipeline, which reduces dependency on extensive bioinformatic expertise, and can use the available validation and documentation for their own quality systems.

Beyond multi-platform support, the pipeline is distinguished by extensive crosstalk between its tools rather than single-purpose tools stitched together. For example, Purple adds copy number, biallelic status and driver likelihood to Sage and Esvee calls; Lilac uses Purple and Sage data to determine allele-specific HLA copy number and somatic HLA alterations; Neo combines Sage and Esvee variants with Isofox expression to identify and prioritize neoepitopes; Linx uses Purple copy number to reconstruct derived chromosomes and detect fusions formed by multiple genomic jumps; and the uniformly annotated variant calls feed machine learning classifiers for HRD (Chord) and tissue of origin (Cuppa).

There are also limitations. Graph-based reference genomes are not yet supported, so events in alternative haplotype paths may be missed, although the most complex such locus, HLA, is handled separately by Lilac. The tools have also not been validated for long-read data or for combined short- and long-read input, which could better resolve structural variants. Its modular, open-source design allows the community to add such components and to integrate further data types, such as long reads, methylation or proteomics, in the same way that DNA and RNA analyses are integrated now, which will likely yield deeper insights than combining the results of stand-alone analyses.

Because the tools and pipeline are open source and optimised for cost and run time, oncoanalyser is well suited for adaptation by the scientific community and as the basis for large cancer genomics initiatives. Standardised processing with uniform outputs that meet international standards is a prerequisite for international programmes that aim to build connected resources, which, combined with rich clinical metadata, will enable research approaches including big data and artificial intelligence (AI) to improve the treatment of future patients.

Oncoanalyser also enables reprocessing of third-party data to harmonize cohorts from different sources^84^. We previously reanalysed >2,500 legacy ICGC and TCGA samples and combined them with the routinely processed Hartwig database to compare primary and metastatic tumours^22^ and to characterize genetic immune escape mechanisms^43^.

The WiGiTS tools are actively maintained, with long-term financial support, to meet emerging clinical and research needs. We foresee an increase in longitudinal measurements in the same patient, from tissue-based initial diagnostics to tumour-informed monitoring of therapy response, residual disease and recurrence, and the detection of resistance mechanisms and new therapeutic targets during tumour evolution, all of which are supported by the current tools. Multi-omics support beyond DNA and RNA, including methylation (5-base) and proteomics, will become important for comprehensive molecular characterization and is part of future WiGiTS developments. We envision WiGiTS and oncoanalyser developing into a universal multi-omics analysis platform that supports molecular testing throughout a patient’s journey and uses all available molecular and clinical information for discovery and personalized decision making in oncology.

## Methods

### WiGiTS tools and oncoanalyser implementation

#### Implementation, reference genome and resource data

Oncoanalyser v3.0.0 (https://nf-co.re/oncoanalyser/3.0.0)^39^, implemented in and optimized for Google Cloud Platform environment, was used for all analyses described here. All analyses used the Hartwig GRCh38 reference genome distributed with oncoanalyser (GRCh38_hmf; GRCh38_masked_exclusions_alts_hlas.fasta; https://nf-co.re/oncoanalyser/3.0.0/docs/usage/#reference-data-urls), in which ALT and HLA contigs are masked, as reads aligned to HLA class I ALT contigs are incompatible with Lilac-based HLA typing and variant calling. Alignment (BWA-MEM2) was performed with soft-clipped supplementary alignments and mate CIGAR tags and retained platform-specific tags (tp/t0 for Ultima Genomics, YC for Roche). The sequencing platform (--sequencing_platform illumina, ultima or SBX) is passed to the WiGiTS tools to enable platform-specific read handling and selects platform-specific panels of normals (PONs). Resource data files were taken from the WiGiTS v3.0 bundle (hmf_pipeline_resources.38_v3.0.0--8; file descriptions at https://github.com/hartwigmedical/hmftools/blob/master/pipeline/README_RESOURCES.md), comprising Ensembl v104 (GENCODE v38) gene and transcript annotation with Ensembl canonical transcripts; the Hartwig driver gene panel^21^; a Sage hotspot list of ∼10,000 variants; gnomAD v3.1.2 population frequencies (merged with v2.1.1 for exome regions)^56^; ClinVar annotations^57^; Hartwig cohort-derived small-variant and structural variant PONs (with dedicated Ultima Genomics and Roche versions); a manually curated list of known pathogenic fusions; ∼6.3 million common gnomAD SNP sites for Amber; 1 kb GC content and mappability profiles for Cobalt; the VIRUSBreakend^41^ Kraken2/NCBI RefSeq viral database^85^; IMGT/HLA allele sequences (downloaded 19 December 2024)^86^; and the 30 COSMIC v2 single-base substitution signatures for Sigs^87^.

#### Read preprocessing and error modelling (Redux)

Redux unmaps reads that have <10 bases aligned outside predefined problematic regions and either lie in a very high-depth region, belong to a discordant pair (inversion, translocation, unmapped mate or fragment >1,000 bp) or carry ≥20 soft-clipped bases; qualifying supplementary and secondary alignments, and supplementary alignments with alignment score <30, are removed, whereas unmapped primary reads are retained in the BAM. Problematic regions (∼0.3% of the genome) comprise recurrent high-depth regions in ten ∼40× germline genomes (maximum depth >250 in ≥3 samples) and homopolymer or dinucleotide repeats ≥30 bp. Without UMIs, duplicates are fragments with identical orientation and unclipped 5′ coordinates of both reads (and identical fragment length for single-end reads); UMI-aware grouping uses a directional network^88^ with an edit distance of 1, and SBX read duplicates are grouped allowing coordinate differences of up to 2 bp. Duplicate marking is not applied to Ultima Genomics data as this is already performed by the Ultima Genomics pre-processing tools during mapping. Each duplicate group is collapsed into a consensus read in which each base is the allele with the highest summed base quality and its quality is reduced in proportion to conflicting evidence. Base-quality recalibration (BQR) tables are derived per trinucleotide context, alternative base, sequencer-reported quality and consensus type from 2 Mb windows on each autosome (all target regions for panels), using reads with MAPQ ≥50 and excluding sites with evidence of real variants; Sage replaces SNV and MNV base qualities by these empirical values. Microsatellite jitter is measured at reference microsatellites (repeat count 4–20; reads with MAPQ ≥50 and ≥5 aligned flanking bases; sites with likely real indels excluded) and fitted per consensus type and repeat unit to asymmetric Laplace distributions (six parameters), which Sage uses to model indel errors in microsatellites. For Ultima Genomics data, consensus type is derived from ppmSeq tags and low-quality homopolymer bases (t0 quality <20) are flagged; for Roche data, base qualities are remapped according to duplex concordance (discordant duplex, simplex or concordant duplex bases).

#### Variant calling and interpretation

Somatic SNVs, MNVs and indels are called by Sage^22^ on tumour and normal Redux BAMs with default settings. Minimum thresholds for the hotspot, panel, high-confidence and low-confidence tiers are, respectively, a tumour quality score of 20, 50, 80 and 140; a tumour VAF of 1.0%, 2.0%, 2.5% and 2.5%; a normal depth of 0, 0, 10 and 10 reads; and a maximum normal VAF of 10%, 4%, 4% and 4%. The panel tier covers the coding and splice regions of canonical transcripts of driver panel genes. Germline small variants are called by a separate Sage run on the normal sample restricted to the configurable germline panel (coding, UTR and canonical splice regions of reportable genes) and germline hotspots (ClinVar pathogenic and likely pathogenic variants). Pave annotates effects on all transcripts (including 1 kb upstream), summarises on the Ensembl canonical transcript, and filters somatic variants against the PON (GRCh38: hotspots, ≥6 samples and ≥5 reads in one sample; panel variants, ≥3 samples and ≥3 reads; other variants, ≥3 samples) and gnomAD (frequency >1.5 × 10^−4^, or >0.01 for hotspot and ClinVar pathogenic variants); potentially pathogenic variants that are rare in the PON are exempted.

Amber^21^ measures B-allele frequencies at heterozygous germline sites (normal VAF 0.40–0.65, depth 0.5–1.5× the median; MAPQ ≥50, base quality ≥30), and Cobalt^21^ computes GC-normalised read-depth ratios in 1 kb windows (GC 0.24–0.67, mappability ≥0.85, MAPQ ≥10), which are segmented by penalised piecewise-constant fitting. Purple^21^ fits purity (0.08–1.0) and ploidy (1–8) by minimising a score that combines the deviation between observed and modelled BAFs and depth ratios with event and somatic-VAF penalties and uses a somatic VAF-based purity estimate for highly diploid or low-purity samples; every Esvee breakend initiates a copy-number segment. Esvee selects soft-clipped, discordant and indel-containing reads, locally assembles junction-supporting reads, realigns the assemblies with BWA-MEM and calls junctions and single breakends with a quality score based on assembly mapping quality and fragment support. Default filters require QUAL ≥30 (60 for panels), ≥4 supporting fragments (≥6 for single breakends) and absence from the SV PON; calls are classified as germline when the normal VAF exceeds 10% of the tumour VAF and normal support exceeds 1% of tumour support. Linx^45^ clusters breakends within 5 kb and by copy-number-based rules, chains them under allele-specific copy-number constraints, and calls fusions (up to four chained links, prioritised by the known-fusion list) and homozygous gene disruptions.

Purple calculates TMB as the number of PASS somatic small variants with VAF ≥5% per Mb (2,859 Mb genome), TML as the number of such missense variants, and the MSI score as the number of PASS indels (<50 bp, VAF ≥2%) in homopolymers (≥5 repeats) or 2–4 bp repeat units (≥4 repeats) per Mb; samples are classified as TMB-high (≥10 per Mb), TML-high (≥140) and MSI (≥4 per Mb). Chord^52^ classifies samples as HR-deficient when the random forest HRD probability is ≥0.5; samples with insufficient indels or MSI are not classified. Sigs fits 96-channel SNV profiles by non-negative least squares. Cuppa^44^ combines multinomial logistic regression classifiers on DNA features (SNV96 profile, genomic SNV distribution in 500 kb bins, drivers, fusions, viral insertions, SV types and TMB) and, when available, RNA features (gene expression and alternative splice junctions), trained on Hartwig and PCAWG samples of 40 cancer subtypes and evaluated by 10-fold cross-validation.

Lilac^43^ types HLA-A, -B and -C at four-digit resolution by fragment-based elimination of IMGT/HLA candidate alleles followed by scoring of allele combinations on fragment coverage with frequency and complexity penalties. It also determines allele-specific copy number and somatic mutations in the tumour. Neo^43^ derives 8–12-mer peptides from missense, inframe, frameshift and stop-lost variants and Linx fusions, and scores HLA presentation with a position-weight-matrix model trained on mass spectrometry immunopeptidome data, weighted by Isofox expression when available.

Peach infers pharmacogenomic haplotypes (e.g. DPYD and UGT1A1) from germline Sage calls. Cider^53^ collects reads anchored at IG and TCR V and J genes (IGH, IGK, IGL, TRA, TRB, TRD and TRG), assembles CDR3 sequences between the conserved V-cysteine and J-phenylalanine/tryptophan anchors and annotates them against IMGT germline genes. Teal counts telomeric reads and converts them to telomere length using Cobalt depth and, for tumours, Purple purity and ploidy. VIRUSBreakend^41^ identifies viral reads and integration sites, and Virusinterpreter reports high-risk viruses (HPV, EBV, HBV, Merkel cell polyomavirus, and HHV-8) with at least one integration or near-complete coverage with clonal depth. Isofox quantifies gene and transcript expression from STAR alignments by expectation maximisation, including unspliced transcripts and GC-bias correction, detects novel splice junctions and fusions, and reports expression percentiles relative to the Hartwig transcriptome cohort.

#### Tumour-only and targeted analyses

Without a matched normal, Sage germline filters are not evaluated, and germline variants and artefacts are removed by the Pave PON and gnomAD filters; Purple additionally hard-filters PON-flagged small variants and SVs and variants in HLA genes. Amber evaluates all candidate sites in the tumour (depth ≥25, VAF ≥2.5%, ≥2 supporting reads), Cobalt normalises tumour depth against diploid regions derived from 100 samples, and Purple fits purity and ploidy without somatic variants and sex chromosomes, taking sex from Amber. Each small variant receives a somatic likelihood (SOM_LH) based on the difference between the distances of its VAF to the expected somatic and germline VAFs given purity and local copy number: HIGH if the somatic distance is smaller by >0.05 or for hotspots, LOW if it is larger by >0.08, and MEDIUM otherwise.

In targeted mode, Redux BQR uses all target regions, Sage runs in high-depth mode (bases with raw quality <30 and reads with discordant or unmapped mates provide no support), Amber uses sites within 300 bp of target regions (tumour depth >25, ≥2 reference and alternative reads, VAF ≥5%), Cobalt depth ratios are normalised by panel-specific target enrichment (segmentation penalty γ = 50), and tools not applicable to targeted data are disabled (Table 1). Panel resources are generated with --mode panel_resource_creation from ≥20 representative samples: Cobalt relative enrichment per target region (median per GC bucket, minimum 0.1), a panel artefact PON (non-hotspot variants observed ≥3 times with quality >40) and Isofox gene-level TPM normalisation (https://github.com/hartwigmedical/hmftools/blob/master/pipeline/README_TARGETED.md).

Panel TMB is estimated from coding, non-hotspot SNVs with VAF 0.05–0.9 and gnomAD frequency <5 × 10^−5^, counting variants with HIGH somatic likelihood as somatic and weighting those with MEDIUM likelihood against the expected number of germline variants, and is scaled to the genome-wide coding territory; MSI is estimated from indel rates at panel microsatellite sites.

#### Tumour-informed ctDNA quantification

Wisp v1.3.1 estimates the tumour fraction (TF) in plasma in a tumour-informed manner, using somatic variants, purity, ploidy and copy number from the matched tumour–normal WGS analysis. Plasma samples are processed with Redux, after which Sage (append mode) counts plasma fragments supporting each tumour-informed variant, and Amber and Cobalt compute B-allele frequencies and read-depth ratios. In the experiments shown, Illumina T/N WGS data was used for tissue analysis and both Illumina and Ultima Genomics WGS was performed on plasma DNA samples.

For the SNV method, PASS somatic SNVs are retained if they are not in the low-confidence tier, have a mappability of 1, a repeat count ≤3, no nearby indel, a germline VAF <1% (or germline base quality <30), and are not likely subclonal (as defined by not having a subclonal likelihood >0.5 with variant copy number <0.7). In the plasma, variants with tumour-allele support must have an average base quality per supporting fragment >18 and an average distance to the read edge of ≥6% of the read length. Outlier variants (≥4 supporting fragments, VAF ≥8× the sample average and >15% of total supporting fragments, re-tested at 30%), likely germline or clonal haematopoiesis, are excluded. The background error rate (ε) is the depth-weighted average of the plasma sample’s Redux BQR error rates for the trinucleotide context and alternative allele of each variant, combining both strands according to the read strand bias. This is evaluated at minimum recalibrated base-quality thresholds of 0, 38, 42 and 45, retaining only variants whose context reaches the threshold, and the threshold giving the lowest LoD is used. TF is calculated as TF = 2v / (VCN + 2v − CN·v), where v = max(AD/DP − ε, 0) over all retained variants, and VCN and CN are the weighted average variant copy number and copy number in the tumour. Because the plasma may not carry all tumour variants, a clonality correction is applied: at higher depth and support, the TF is set to the highest peak of a kernel density estimate of per-variant TFs (VAF peak); at low support, a model estimates the fraction of dropped-out variants from the ratio of variants with one versus multiple supporting fragments (low count). The confidence interval is derived from the 1% and 99% Poisson quantiles of the supporting fragment count. ctDNA is detected when the number of supporting fragments is significantly higher than expected from ε (one-sided Poisson test, p < 0.01), and the LoD is the TF at which this test would reach p = 0.01, given the total fragment depth and ε.

Wisp additionally estimates TF from LOH, using the allele fraction of the lost allele at heterozygous sites in tumour LOH regions (median of per-region TFs; detected at p < 0.01, with an LoD at p = 0.01). It also estimates TF from copy number, by regressing plasma Cobalt GC-normalised depth ratios against integer tumour copy-number levels 0–6. For copy number, the LoD is 0.4% / √(aneuploidy score) / (clonal proportion)³, and ctDNA is detected when TF exceeds the LoD.

#### Quality control and reporting

Bamtools computes coverage (MAPQ ≥20, base quality ≥10, capped at 250×), fragment length, duplicate and mapping metrics. Qsee compares these, and Redux, Cobalt, Esvee and Purple metrics, with reference cohort distributions that can be provided by the user and assigns PASS, WARN or FAIL using default thresholds (for WGS, for example, FAIL if <95% of reads are mapped, and WARN if mean tumour or normal coverage is <70× or <20×, respectively, or the duplicate rate is >30%). Purple flags FAIL_CONTAMINATION (Amber-estimated contamination >10%), FAIL_NO_TUMOUR, FAIL_TINC (Sage tumour-in-normal contamination ≥25%), WARN_DELETED_GENES (>280 homozygously deleted genes), WARN_HIGH_COPY_NUMBER_NOISE (>220 unsupported copy-number segments), WARN_GENDER_MISMATCH and WARN_LOW_PURITY (<20%). Amber estimates contamination with a Poisson model of alternative-allele reads at sites that are homozygous reference in the normal, and checks sample identity at ∼1,000 SNP sites. Orange compiles all outputs into PDF and JSON reports (Supplementary Data 1 and 2).

### Samples and sequencing

#### Reference cell lines and public data

Tumour and matched normal cell line DNA (COLO829 CRL-1974 and CRL-1980, HCC1187 CRL-2322D and CRL-2323D, HCC1395 CRL-2324D and CRL-2325D, HCC1954 CRL-2338D and CRL-2339D) was obtained from ATCC, and HG008 DNA (batch 0823p23) was kindly provided by J. Zook (National Institute of Standards and Technology, United States). For COLO829, HCC1187, HCC1395 and HCC1954, WGS data were generated from a single batch of DNA on all three platforms. For HG008, Illumina PCR-free (NovaSeq 6000, batch 0823p23) was obtained from Genome in a Bottle^59^ (https://ftp-trace.ncbi.nlm.nih.gov/ReferenceSamples/giab/data_somatic/HG008/Liss_lab/), and Ultima Genomics, Roche and Illumina PCR-based data (Novaseq X) were generated in-house.

#### Patient samples and Hartwig cohort

Two patients enrolled in the CPCT-02 study (NCT01855477), approved by the medical ethics committee of the University Medical Center Utrecht^21^, were analysed: a metastatic breast cancer (H00005238) and a soft-tissue leiomyosarcoma (H00006429). Patients provided written informed consent, including for research use and publication of genomic data. For each patient, fresh-frozen (FF) and FFPE tumour biopsies sampled at different time points were sequenced; FF tumour and normal WGS data are available in the Hartwig database. Cohort analyses using Cider, Teal, Virusinterpreter, Lilac, Linx and Isofox (Extended Data Fig. 9) and vignettes (Extended Data Fig. 10) were generated automatically from oncoanalyser output and clinical data of ∼9,000 patients in the Hartwig database using custom queries and scripts (code available at https://github.com/hartwigmedical/oncoanalyser-paper).

#### Library preparation and sequencing

All in-house WGS libraries were prepared on a Beckman Coulter Biomek i7 from 70 ng genomic DNA. Illumina libraries were prepared with KAPA EvoPlus v2 reagents using enzymatic fragmentation and 9 PCR amplification cycles and sequenced with 2 × 150 bp reads on a NovaSeq X (10B flow cell with 300 cycles: HCC1187, HCC1395, HCC1954, and HG008) or Novaseq 6000 (S4 flowcell with 300 cycles: COLO829, patient samples). Ultima Genomics libraries were prepared with NEBNext UltraShear enzymatic fragmentation and the NEBNext Ultra II End Repair/dA-Tailing and Ligation modules and sequenced on a UG100 with the standard ppmSeq protocol. Roche SBX libraries were prepared according to the AXELIOS 1 Germline WGS Workflow v1.0 (2.5 h linear amplification) using enzymatic fragmentation and sequenced on an AXELIOS 1 with the Duplex 1.1 run protocol. Targeted libraries of the four ATCC cell lines and both patients were prepared with the HMF oncopanel v3 (∼750 genes) with 70 ng of input, 12 pre-enrichment PCR cycles and 10 post-enrichment PCR cycles and sequenced on Illumina Novaseq X.

#### ctDNA library preparation and sequencing

COLO829 (v008) ctDNA mimic dilution series for Illumina sequencing were made by sonication of T and N cell line DNA on a Covaris LE220 using microTUBE-50 Strip V2 with target peak 150 bp. Before mixing, fragmented samples were cleaned with Ampure beads (3:1), Qubit quantified and mixed in different dilutions. 20 ng DNA input was used for library prep for Illumina sequencing with KAPA EvoPlus using 8 PCR cycles. Sequencing was done on Illumina Novaseq 6000 (2×150 bp) to a depth of 32–40×. The COLO829 (v012) ctDNA dilution series for Ultima sequencing were made by enzymatic fragmentation using NEBNext Ultrashear and purified and mixed similar as the titration series for Illumina Sequencing. 20 ng DNA input was used for library prep for Ultima sequencing using NEBNext® Ultra™ II End Repair/dA-Tailing Module and NEBNext® Ultra™ II Ligation Module for library prep. Sequencing was done on the Ultima UG100 with ppmSeq to a depth of 32–40× WGS.

### Data processing and benchmarking

#### Alignment, downsampling and pipeline runs

Illumina reads were aligned within oncoanalyser; Ultima Genomics and Roche reads were aligned on-instrument (UG 100 software release 1.8.5, using Ultima Aligner v2.1.2 and the AXELIOS on-board alignment workflow, using Parabricks fq2bam v4.8, respectively) and analysed from CRAM or BAM files. FF patient tumour–normal runs started from CRAM files in the Hartwig database. For cross-platform comparisons, tumour and normal data were downsampled to ∼100× and ∼35× deduplicated coverage, respectively. Downsampling was done with samtools^89^ 1.16.1 with default seed. All data were processed with oncoanalyser v3.0.0 with default settings and the appropriate – sequencing platform option. Cell lines were analysed in tumour–normal and tumour-only mode on all platforms, and as tumour-only HMF oncopanel v3 runs (Illumina-only; not including HG008). For each patient, an FF tumour–normal, and an FFPE tumour–normal run (using the same normal as for the FF) and a tumour-only panel run were generated. For the cell line tumour-only runs, the Purple purity range was restricted to 0.70–1.0, because Amber cannot distinguish LOH from homozygous germline sites in samples of ∼100% purity without a normal (Supplementary Note).

Run times and costs (Supplementary Table 3) were taken from run logs of single Google Cloud Platform spot virtual machines (europe-west4: n4d-standard-48; n4d-standard-80 for FASTQ input, runs performed between June and October 2026).

#### Variant selection and read-processing metrics

All variant-level analyses used PASS records from Purple output (somatic small-variant and SV VCFs, copy-number segments and purity estimates). Small variants were counted at a tumour VAF ≥10%; SVs and copy-number segments were not VAF-filtered. Copy-number segments were counted as altered if their copy number was ≤0.5 or ≥3× the sample ploidy, and SV classes were taken from SVTYPE (DEL, DUP, INS, INV, BND and SGL). Reportable drivers (Fig. 3c) combine REPORTED small variants, Purple amplification and deletion drivers and Linx disruption drivers; circos plots are standard Purple output. Extended Data Fig. 1 combines Sage variant visualisation output with an IGV^54^ view of the same variant.

Read-processing metrics (Figs. 1d and 2a; Extended Data Figs. 3a and 5a) were taken from Bamtools summaries (yield, duplicate rate, coverage and uniformity as MAD/median coverage) and Redux outputs. Unmapped fractions per reason (high depth, soft clip, chimeric) were parsed from Redux logs and expressed relative to total reads, and raw yield was back-calculated from the post-Redux yield and the unmapped fraction. BQR results for non-consensus reads are shown as the count-weighted change in quality (recalibrated minus original), folded to the six pyrimidine substitution classes, per original-quality bin (Fig. 1d), and as the absolute recalibrated quality of each of the 96 pyrimidine-referenced substitution types (six classes × 16 trinucleotide contexts) in the highest original-quality bin, with the two strand-specific rows behind each type combined in error space (Fig. 2a). Microsatellite insertion and deletion error rates were calculated from Redux microsatellite tables for non-consensus reads per repeat class (A/T, C/G, 2 bp and ≥3 bp units) and reference length (≥20,000 reads) and expressed as Phred scores (−10 log_{10} rate). Mutational profiles use the 96 SBS and 83 ID COSMIC channels^77^ derived from Sage trinucleotide, repeat and microhomology annotations; VAF distributions use 0.04-wide bins.

#### Truth-set benchmarking

HG008 somatic SNV and indel calls were benchmarked against the GIAB HG008 tumour–normal somatic small-variant draft benchmark v0.3 (25 April 2026; https://ftp-trace.ncbi.nlm.nih.gov/ReferenceSamples/giab/data_somatic/HG008/Liss_lab/analysis/NIST_HG008-T_somatic-smvar_DraftBenchmark_V0.3-20260425/)^59^. Tumour and normal data were downsampled to ∼90× and ∼30× deduplicated coverage, respectively (Table 2); results without downsampling are given in Supplementary Table 2. For oncoanalyser, somatic small variants were taken from the Purple VCF and, unlike in the other analyses, records filtered only by the PON or PONGnomad filters were counted as PASS; MNVs were split into SNVs with bcftools^89^ v1.24, as the benchmark does not define MNVs. Downsampled Illumina data were also analysed with DRAGEN^36^ v4.5.4 with default somatic tumour–normal settings, using PASS records only, as PON and gnomAD filtering is applied at a later stage; non-downsampled DRAGEN v4.2.4 results were obtained from NIST (https://ftp-trace.ncbi.nlm.nih.gov/ReferenceSamples/giab/data_somatic/HG008/Liss_lab/analysis/DRAGEN-v4.2.4_ILMN-WGS_20240312/standard/). For both pipelines, calls with a VAF <10% were removed before scoring. Call sets were compared with the benchmark using Aardvark^90^ v0.10.5 with genotype-level (GT) metrics, and calls matching a benchmark variant with a different number of assigned allele copies (EA mismatches) were counted as true positives. Each comparison was restricted to one of five region sets, provided with the --bedfile argument: the GIAB high-confidence regions (2.43 Gbp; Table 2) and, as sensitivity analyses (Supplementary Table 1), the full benchmark regions (genome-wide), the Ultima Genomics high-confidence regions (https://ultima-public-data.s3.amazonaws.com/WGS/agbt_2025_reference_set/UG-High-Confidence-Regions/ug_hcr.bed) excluding reference homopolymers ≥9 bp, and both high-confidence region sets after excluding benchmark variants within 50 bp of a germline variant (no germline interference). Combined region files were generated with BEDTools^91^ v2.31. Recall, precision and F1 were calculated as TP/(TP+FN), TP/(TP+FP) and their harmonic mean, respectively.

#### Concordance analyses

Variants were matched on chromosome, position, reference and alternative allele, and included if they reached a VAF ≥10% in at least one of the compared runs. Cross-platform concordance (Fig. 2c) was assessed for SNVs and indels summed over the cell lines sequenced on all three platforms, without designating a truth set. FF and FFPE calls (Extended Data Figs. 5 and 6) were compared per patient within GIAB high-confidence regions (NISTv3.3.2 HG001, GRCh38), with the FF tumour–normal run as truth. Each false negative was attributed to the FFPE Sage filters that removed it (or to removal by Purple) or, when Sage reported no record, to the read evidence in the FFPE BAM (excluding duplicate, secondary, supplementary, QC-failed and MAPQ <1 reads): no coverage, no alternative-allele support, reduced support (<3 alternative reads and fewer than in FF), low coverage (<15 reads or <50% of the FF depth), or not called despite adequate evidence. The PCR-free versus PCR-based comparison (Extended Data Fig. 3) used HG008 Illumina PCR-free data downsampled to the coverage of the PCR-based library (90× tumour, 30× normal). Tumour-only and tumour–normal results (Extended Data Fig. 8) were compared with Compar v1.6.0 (https://github.com/hartwigmedical/hmftools/tree/master/compar) at the reportable level with default thresholds (except for Lilac fragment counts and tumour copy number), restricted to the 14 categories available for tumour-only mode. Records were classified as shared (including annotation-only differences, and Lilac records differing only in HLA-Y status or fragment counts), major differences (changing a reported result, e.g. QC status, TMB, TML or MSI status crossing reporting thresholds, sex, fit method, HLA alleles), minor differences, or present in one run only.

Each discordant reportable record was reviewed manually, by inspecting the relevant intermediate pipeline files for evidence of matching germline and somatic calls and by comparing event locations with regions of known aneuploidy in the reference cell lines (see Supplementary Note), and was assigned one of the following root causes: germline driver, unresolved LOH without a matched normal, non-diploid matched normal, ploidy-dependent amplification threshold, germline variant called as somatic, or other. Panel tumour-only runs (Fig. 4) were compared with WGS tumour–normal runs within the panel capture regions, with SNVs and MNVs pooled and indels scored separately. Somatic likelihood was taken from the panel Purple VCF and driver likelihood from the Purple driver catalogue of the calling run (WGS for false negatives), binned as high (≥0.8), medium (0.2–0.8) and low (<0.2).

### Statistics and reproducibility

No statistical method was used to predetermine sample size; reference cell lines and patient samples were selected as commonly used benchmarks and as examples of typical clinical input (FFPE, tumour-only, targeted panel). Analyses are descriptive: variant counts, overlaps and benchmark metrics (recall, precision, F1) are reported without statistical testing. Variants were excluded only as described above (non-PASS, VAF <10%, outside benchmark regions). Randomization and blinding were not applicable.

## Use of AI

Claude (Opus 5.5) was used to improve language, generate code for analyses, and double-check the methods section for completeness.

## Reporting summary

Further information on research design is available in the Nature Portfolio Reporting Summary linked to this article.

## Data availability

All oncoanalyser output used here (except the patient samples, which are privacy-sensitive and access controlled) is available in a public Google Cloud Storage bucket, gs://hartwig-oapaper-celllines. An overview of all samples, sequencing platforms, pipeline runs and their locations is given in Supplementary Table 4. All raw sequencing data for the cell lines is deposited in the European Nucleotide Archive (ENA) under study accession PRJEB129913. All newly generated HG008 data is also available from the Genome in a Bottle FTP (https://ftp-trace.ncbi.nlm.nih.gov/ReferenceSamples/giab/data_somatic/HG008/Liss_lab/).

Access-controlled patient data (CRAM, VCF, biomarkers) from the Hartwig database (https://doi.org/10.83228/hmdb-hg38) can be requested through standard data request procedures as detailed at https://www.hartwigmedicalfoundation.org/en/data/data-access-request/ and is made available on a secure cloud platform. All patient cohort data used in this paper was accessed on Nov 10, 2026.

## Code availability

All custom code for data processing, benchmarking, and figure generation is available at https://github.com/hartwigmedical/oncoanalyser-paper. Each figure is reproduced by one self-contained Jupyter notebook or R script. Each notebook stages only the files it needs, re-uses the local cache, and can be pointed at any other oncoanalyser 3.0.x run directory. Extended Data Fig. 9 uses the patient-database schema to load cohorts and can be reproduced with cohort data requested from Hartwig Medical Foundation, and is generated with WebR 0.3.0, runtime 4.6.0. Notebook figures were generated with Python 3.14.7, matplotlib 3.11.0, matplotlib-venn 1.1.2, numpy 2.4.6, pandas 3.0.3 and scipy 1.17.1; Extended Data Fig. 6 additionally requires samtools and tabix (htslib ≥ 1.21) for indexed BAM and VCF access. Oncoanalyser is available at https://github.com/nf-core/oncoanalyser and the underlying individual tools called WiGiTS are versioned and available at https://github.com/hartwigmedical/hmftools.

## Author contributions

C.S., P.P., T.G., L.N., H.W.L., J.C., M.C., T.L., R.J., D.v.B., and K.D. developed pipeline tools; S.W. and O.H. developed the oncoanalyser Nextflow pipeline; J.S. and E.d.B. generated data; J.v.T., E.v.D., Y.v.d.P., D.K., M.M., S.D., R.H., J.U. and J.d.L. analysed data and generated figures; P.P., E.d.B., J.d.L., F.M.-J. and E.C. designed and supervised the work; E.C. wrote the manuscript; all authors read, commented on, and approved the manuscript.

## Acknowledgements

We thank Justin Zook for providing HG008 cell line DNA and guidance on HG008 benchmarking.

## Supplementary Note – Reference cell-line artefacts

Two artefacts specific to the reference cell lines affect some results in this study. First, two matched normal cell lines carry germline copy-number changes acquired during cell-line derivation. Second, tumour-only purity fitting can fail for samples close to 100% purity. Neither is expected to occur at meaningful frequency in patient samples, and each is accounted for in the analyses reported in the main text.

### 1. Germline copy-number changes in two matched normal cell lines

The matched normal cell lines of HCC1187 and HCC1395 (HCC1187BL and HCC1395BL) carry large copy-number changes that a normal diploid genome does not (Supplementary Fig. 1). They were most likely acquired during derivation or culture of the cell lines. The WiGiTS tools use the matched normal as the germline reference for both read depth and allele frequencies, so these regions produce artefacts in tumour–normal mode.

#### HCC1187

HCC1187BL carries three copies of chromosomes 11, 13 and 14 (Supplementary Fig. 1a). As a result:

• Somatic deletion calls on chromosomes 11, 13 and 14 are unreliable.

• The number of deleted genes is inflated, which triggers the Purple WARN_DELETED_GENES QC flag in tumour–normal mode. The flag disappears in tumour-only mode, which confirms that it originates in the normal (Extended Data Fig. 8b).

• The genome-wide LOH fraction reported by Purple is incorrect.

#### HCC1395

HCC1395BL has lost one copy of chromosome arms 6p and 16q and one X chromosome (Supplementary Fig. 1b). Germline heterozygous sites on 6p and 16q therefore appear homozygous in the normal. As a result:

• LOH annotation of tumour events on 6p and 16q is unreliable.

• Amber detects a contamination signal in the tumour on all three platforms, because tumour reads carrying the allele lost from the normal look like foreign DNA. Only for Ultima Genomics data does the signal exceed the threshold, because the contamination signal is calculated differently for that platform; that run is flagged FAIL_CONTAMINATION, while the Illumina and Roche SBX runs pass. The tumour sample itself is not contaminated.

Discordant results between tumour–normal and tumour-only runs that fall in these regions are classified as “non-diploid matched normal” in the root-cause analysis (Extended Data Fig. 8c).

### 2. Tumour-only purity fits for samples near 100% purity

In tumour-only mode, Purple initially fitted a purity of about 50% for HCC1187 and HCC1954, whose purity is close to 100% (Extended Data Fig. 8b). Without a matched normal, Amber cannot distinguish germline heterozygous sites in regions of LOH from homozygous germline sites and excludes both. In a nearly pure sample, however, exactly these LOH sites carry the clearest evidence of high purity.

Without them the fit becomes fragile, with two almost equally likely solutions at about 50% and about 100% purity, whose scores differ by only 5–6%. For these two samples, Purple narrowly chose the 50% solution.

For all cell-line tumour-only runs, we therefore restricted the Purple purity search range to 0.70–1.0 (Methods). This recovered purity fits close to 100% purity for HCC1187 and HCC1954, consistent with their tumour–normal fits and did not change the fits of the other cell lines. The issue affects only tumour-only analysis of samples with a purity above about 98%, which are rare among clinical solid-tumour biopsies; tumour–normal analysis is not affected. A fix is planned for oncoanalyser v3.1.

**Supplementary Figure 1.**
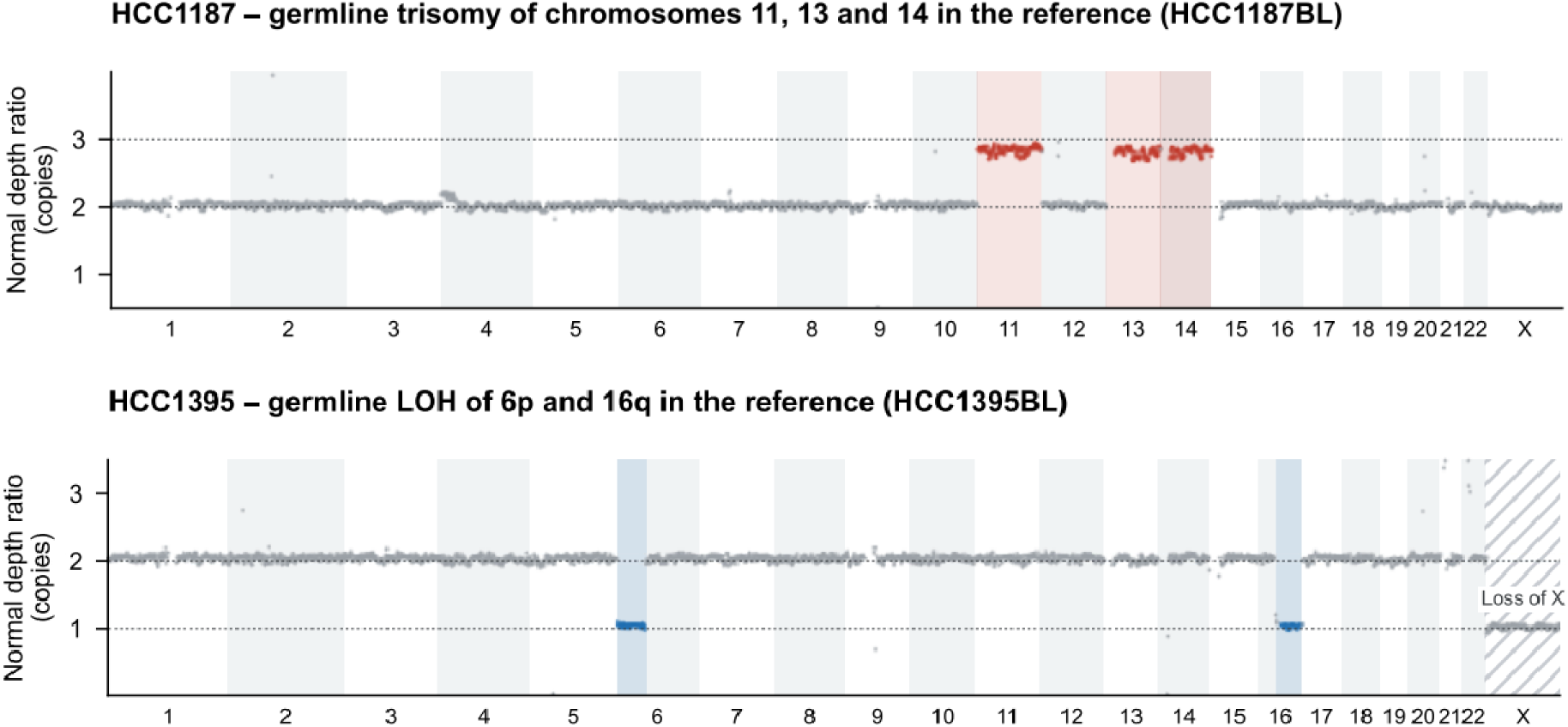
Germline copy-number changes in the matched normal cell lines. The normalised read-depth ratio of each matched normal is plotted along the genome as copy number, with dotted lines marking the expected levels. **a**, HCC1187BL carries three copies of chromosomes 11, 13 and 14 (red). **b**, HCC1395BL carries one copy of chromosome arms 6p and 16q (blue) and a single X chromosome (hatched).

