## Supplementary Data 1 for "Integrated open-source tools for comprehensive, platform-agnostic cancer genome analysis with oncoanalyser"

### ORANGE Report (Research Use Only)

**SAMPLE**
**COLO829v012T**

| PRIMARY TUMOR | PURITY | PLOIDY | FIT METHOD | QC |
| --- | --- | --- | --- | --- |
| NOT SPECIFIED | 99% (97%-100%) | 3.00 (2.96-3.05) | NORMAL | PASS |

| PIPELINE VERSION | GENOME VERSION | SEQUENCING TYPE | PIPELINE | SAMPLES | DATE ANALYSED |
| --- | --- | --- | --- | --- | --- |
| OA_V3_0 | V38 | ILLUMINA | WHOLE GENOME | TUMOR / NORMAL | 2026-08-24 |

#### Driver Summary

| | |
| --- | --- |
| Somatic variant: | 7 (BRAF, CDKN2A, HDAC2, TERT) |
| Somatic copy number: | 2 (PTEN) |
| Somatic disruption: | 2 |
| Germline variant: | None |
| Germline copy number: | None |
| Germline disruption: | None |
| Fusion drivers: | None |
| Viral presence: | None |
| Whole genome duplicated: | Yes |
| DPYD status: | *1 HOM (Normal Function) |

#### Genome Wide Biomarkers

| | |
| --- | --- |
| Microsatellite indels per Mb: | 0.1 (Stable) |
| Tumor mutations per Mb: | 14.3 (High) |
| Tumor mutational load: | 195 (High) |
| HR deficiency score: | 0.0 (Proficient) |
| LOH proportion: | 15% |
| Number of SVs: | 117 |
| CUPPA cancer type: | Skin: Melanoma (100%) |

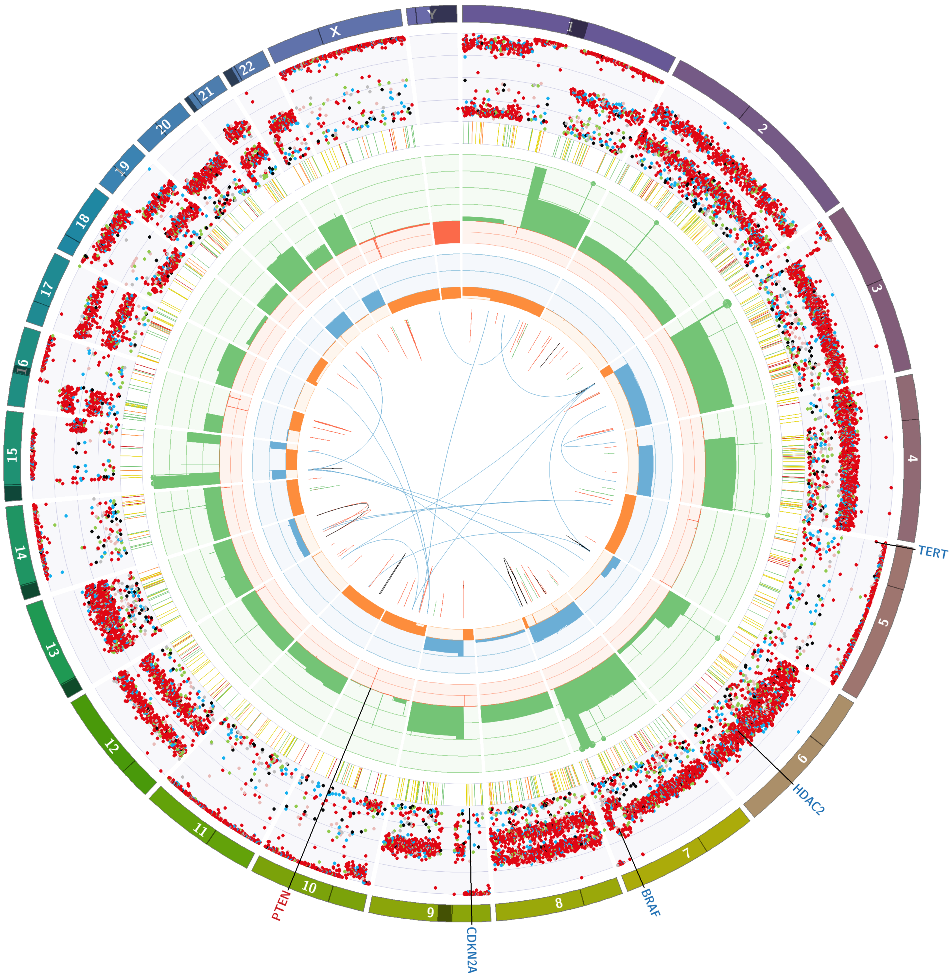

### Somatic Findings

#### Small Variants (8)

| GENE | POSITION | HGVS | AF | DEPTH | COPIES | HOTSPOT | BIALL | CLONAL | DRIVER |
| --- | --- | --- | --- | --- | --- | --- | --- | --- | --- |
| BRAF | chr7:140753336 | c.1799T>A [p.Val600Glu] | 0.62 | 237 | 3.8 of 6.0 | Yes | 2% | 100% | 100% |
| CDKN2A | chr9:21971154 | c.203_204delCG [p.Ala68fs] | 1.00 | 96 | 2.0 of 2.0 | Near | 100% | 100% | 100% |
| CDKN2A | chr9:21971154 | c.246_247delCG [p.Gly83fs] | 1.00 | 96 | 2.0 of 2.0 | Near | 100% | 100% | 100% |
| TERT | chr5:1295113 | c.-125_-124delCCinsTT | 0.86 | 73 | 1.7 of 2.0 | Yes | 93% | 100% | 100% |
| HDAC2 | chr6:113943504 | c.1225C>T [p.Arg409*] | 0.45 | 94 | 1.0 of 2.2 | No | 2% | 100% | 33% |
| GRIN2A | chr16:10180333 | c.79G>T [p.Ala27Ser] | 0.07 | 121 | 0.2 of 3.1 | No | 2% | 0% | 14% |
| SF3B1 | chr2:197402055 | c.2153C>T [p.Pro718Leu] | 0.65 | 115 | 2.0 of 3.0 | No | 2% | 100% | 14% |
| TP63 | chr3:189886541 | c.1497G>T [p.Met499Ile] | 0.55 | 150 | 2.2 of 4.0 | No | 2% | 100% | 0% |

#### Amplifications and Deletions (2)

| LOCATION | GENE | TYPE | RANGE | MIN CN | MAX CN | REL CN | ARM CN | DRIVER |
| --- | --- | --- | --- | --- | --- | --- | --- | --- |
| chr10q23.31 | PTEN | DEL | PARTIAL | 0.0 | 2.0 | 0.0 | 2.0 | HIGH |
| chr14q24.1 | RAD51B | LOH | PARTIAL | 3.0 | 3.0 | 1.0 | 3.0 | LOW |

#### Fusions (0)

NONE

#### Disruptions (1)

| GENE | POSITION | ZYGOSITY | CONTEXT | TYPE | JCN | UNDISRUPTED CN | DRIVER |
| --- | --- | --- | --- | --- | --- | --- | --- |
| PTEN | chr10:87940542 - chr10:87952584 | HOM | Intron 5 - Intron 6 | DEL | 2.0 | 0.0 | LOW |

#### Viruses (0)

NONE

#### Arm Copy Number Abberations

| CHROMOSOME | ARM | TYPE | CN | REL CN | DRIVER |
| --- | --- | --- | --- | --- | --- |
| chr1 | Q | GAIN | 3.9 | 1.4 | HIGH |
| chrY | P | LOSS | 0.0 | 0.0 | HIGH |
| chrY | Q | LOSS | 0.0 | 0.0 | HIGH |
| chr1 | P | LOSS | 2.3 | 0.7 | LOW |
| chr3 | Q | GAIN | 4.0 | 1.3 | LOW |
| chr4 | P | LOSS | 2.0 | 0.7 | LOW |
| chr4 | Q | GAIN | 3.8 | 1.3 | LOW |
| chr5 | P | LOSS | 2.0 | 0.7 | LOW |
| chr5 | Q | LOSS | 2.0 | 0.7 | LOW |

THE TABLE CONTINUES ON THE NEXT PAGE

#### Arm Copy Number Abberations

CONTINUED FROM THE PREVIOUS PAGE

| CHROMOSOME | ARM | TYPE | CN | REL CN | DRIVER |
| --- | --- | --- | --- | --- | --- |
| chr7 | P | GAIN | 4.0 | 1.3 | LOW |
| chr7 | Q | GAIN | 4.0 | 1.4 | LOW |
| chr9 | Q | GAIN | 3.8 | 1.3 | LOW |
| chr10 | P | LOSS | 2.2 | 0.7 | LOW |
| chr10 | Q | LOSS | 2.0 | 0.7 | LOW |
| chr16 | Q | LOSS | 2.0 | 0.7 | LOW |
| chr18 | P | LOSS | 2.0 | 0.7 | LOW |
| chr18 | Q | LOSS | 2.2 | 0.7 | LOW |
| chr20 | P | GAIN | 4.0 | 1.3 | LOW |
| chr20 | Q | GAIN | 4.0 | 1.3 | LOW |
| chr22 | Q | GAIN | 4.0 | 1.3 | LOW |
| chrX | P | GAIN | 1.9 | 1.3 | LOW |
| chrX | Q | GAIN | 1.9 | 1.3 | LOW |

#### Signature Allocations (12)

| SIGNATURE | ETIOLOGY | ALLOCATION | PERCENT |
| --- | --- | --- | --- |
| Sig7 | Ultraviolet light exposure | 23571 | 60% |
| Sig2 | APOBEC activity | 3864 | 10% |
| Sig8 | Unknown | 2348 | 6% |
| Sig4 | Tobacco smoking | 2274 | 6% |
| Sig18 | Reactive oxygen species | 2234 | 6% |
| Sig12 | Unknown | 1667 | 4% |
| Sig11 | Temozolomide treatment | 1536 | 4% |
| Sig17 | Unknown | 998 | 3% |
| Sig28 | Unknown | 553 | 1% |
| MISALLOC | - | 4965 | 13% |

#### Structural Driver Plots (3)

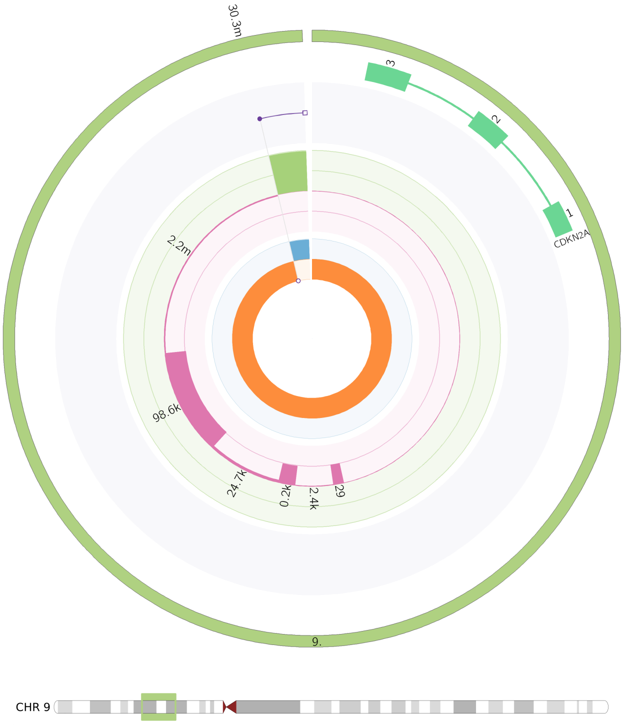


30.3m
3
2
1
CDKN2A
2.2m
98.6k
24.7k
0.2k
2.4k
29
9.
CHR 9


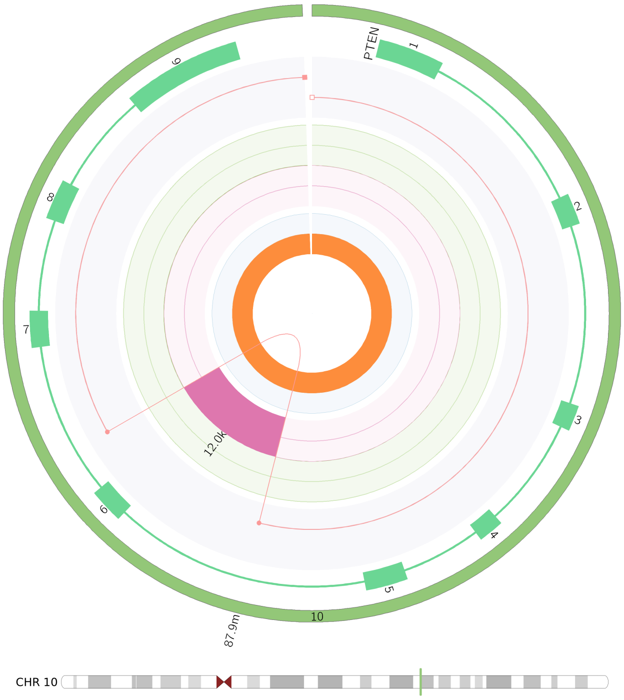


PTEN
1
2
3
4
5
6
7
8
9
12.0k
87.9m
10
CHR 10


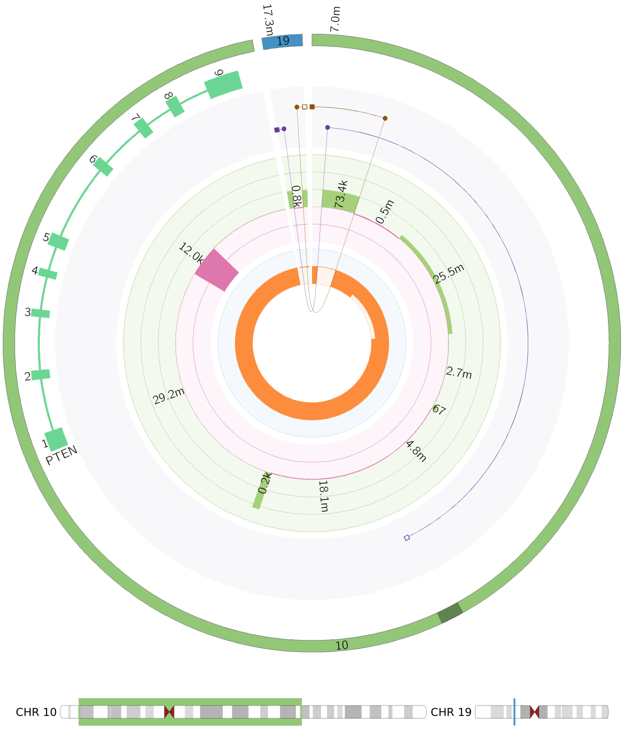


17.3m
19
7.0m
9
8
7
6
5
4
3
2
1
PTEN
0.8k
73.4k
0.5m
25.5m
2.7m
67
4.8m
18.1m
0.2k
29.2m
12.0k
10
CHR 10
CHR 19

### Germline Findings

#### Small Variants (0)

NONE

#### Amplifications and Deletions (0)

NONE

#### Disruptions (0)

NONE

#### Chromosomal aberrations (0)

NONE

#### Pharmacogenetics (1)

| GENE | HAPLOTYPE | GENOTYPE | FUNCTION | LINKED DRUGS | SOURCE |
| --- | --- | --- | --- | --- | --- |
| DPYD | *1 | HOM | Normal Function | 5-Fluorouracil;Capecitabine;Tegafur | PHARMGKB |

### Immunology

#### HLA Class I Alleles

| ALLELE | QC STATUS | REF FRAGS | TUMOR FRAGS | TUMOR CN | SOMATIC MUTATIONS |
|---|---|---|---|---|---|
| A*01:01 | PASS | 258 | 706 | 2.0 | NONE |
| A*01:01 | PASS | 258 | 706 | 1.4 | NONE |
| B*08:01 | PASS | 216 | 640 | 1.4 | NONE |
| B*40:02 | PASS | 212 | 751 | 2.0 | NONE |
| C*03:04 | PASS | 250 | 803 | 2.0 | NONE |
| C*07:01 | PASS | 225 | 620 | 1.4 | NONE |

#### HLA Class II Alleles

| ALLELE | QC STATUS | REF FRAGS | TUMOR FRAGS | TUMOR CN | SOMATIC MUTATIONS |
|---|---|---|---|---|---|
| DPA1*01:03 | PASS | 126 | 436 | 2.0 | NONE |
| DPA1*02:01 | PASS | 100 | 282 | 1.4 | NONE |
| DPB1*01:01 | PASS | 150 | 374 | 1.4 | NONE |
| DPB1*02:01 | PASS | 129 | 491 | 2.0 | NONE |
| DQA1*05:01 | PASS | 92 | 291 | 2.0 | NONE |
| DQA1*05:05 | PASS | 99 | 296 | 1.4 | NONE |
| DQB1*02:01 | PASS | 106 | 313 | 1.4 | NONE |
| DQB1*03:01 | PASS | 113 | 415 | 2.0 | NONE |

### Tissue of Origin

#### Probabilities by classifier

Cancer group (strips) and subtype (label)

| | | | Bone/Soft tissue | | | | | | | Breast | | CNS | | | | | Gynecologic | | HPB | | | Head and neck | | | Kidney | | Lung | | | | | Myeloid | | NET | | | | Skin | | | |
|---|---|---|---|---|---|---|---|---|---|---|---|---|---|---|---|---|---|---|---|---|---|---|---|---|---|---|---|---|---|---|---|---|---|---|---|---|---|---|---|---|---|
| | | Anogenital | Cartilaginous neoplasm | GIST | Leiomyosarcoma | Liposarcoma | Osteosarcoma | Undiff. sarcoma | Other | Triple negative | Other | Glioma | Medulloblastoma | Pilocytic astrocytoma | Colorectum/Small intestine/Appendix | Esophagus/Stomach | Endometrium | Ovary/Fallopian tube | Bile duct/Gallbladder | Liver | Pancreas | Adenoid cystic | Salivary gland | Other | Chromophobe | Other | Non-small cell: LUAD | Non-small cell: LUSC | Small cell | Lymphoid tissue | Mesothelium | Acute myeloid leukemia | Myeloproliferative neoplasm | Colorectum/Small intestine | Lung | Pancreas | Prostate | Melanoma | Other | Thyroid gland | Urothelial tract |
| DNA | [GROUP] DNA COMBINED | 0 | 0 | | | | | | | 0 | | 0 | | | 0 | 0 | 0 | | 0 | | | 0 | | | 0 | | 0 | | | 0 | 0 | 0 | | 0 | | | 0 | 1 | | 0 | 0 |
| | DNA COMBINED | 0 | 0 | 0 | 0 | 0 | 0 | 0 | 0 | 0 | 0 | 0 | 0 | 0 | 0 | 0 | 0 | 0 | 0 | 0 | 0 | 0 | 0 | 0 | 0 | 0 | 0 | 0 | 0 | 0 | 0 | 0 | 0 | 0 | 0 | 0 | 0 | 1 | 0 | 0 | 0 |
| | GENOMIC POSITION | 0 | 0 | 0 | 0 | 0 | 0 | 0 | 0 | 0 | 0 | 0 | 0 | 0 | 0 | 0 | 0 | 0 | 0 | 0 | 0 | 0 | 0 | 0 | 0 | 0 | 0 | 0 | 0 | 0 | 0 | 0 | 0 | 0 | 0 | 0 | 0 | 1 | 0 | 0 | 0 |
| | SNV96 | 0 | 0 | 0 | 0 | 0 | 0 | 0 | 0 | 0 | 0 | 0 | 0 | 0 | 0 | 0 | 0 | 0 | 0 | 0 | 0 | 0 | 0 | 0 | 0 | 0 | 0 | 0 | 0 | 0 | 0 | 0 | 0 | 0 | 0 | 0 | 0 | 1 | 0 | 0 | 0 |
| | EVENT | 0 | 0 | 0 | 0 | 0 | 0 | 0 | 0 | 0 | 0 | 0 | 0 | 0 | 0 | 0 | 0 | 0 | 0.01 | 0.1 | 0 | 0 | 0 | 0 | 0 | 0 | 0 | 0 | 0 | 0 | 0 | 0 | 0 | 0 | 0 | 0 | 0 | 0.87 | 0 | 0 | 0 |
| **SNV96: Mutational signatures** | | | | | | | | | | | | | | | | | | | | | | | | | | | | | | | | | | | | | | | | | |
| signature | AID/APOBEC (Sig2/13) = 4019 (10.18%) | 0.57 | 239 | 3.4 | 2.5 | 3.1 | 0.98 | 1.7 | 0.99 | 0.92 | 0.78 | 0.99 | 34 | 442 | 0.99 | 0.94 | 0.95 | 0.97 | 0.97 | 1.5 | 1 | 43 | 0.91 | 0.65 | 7.4 | 1 | 0.65 | 0.57 | 0.94 | 0.99 | 3.8 | 209 | 165 | 4 | 4.9 | 0.98 | 1 | 0.33 | 0.52 | 0.96 | 0.34 |
| | Smoking (Sig4) = 2365 (5.99%) | 0.99 | Inf | 17 | 0.99 | 211 | 2.4 | 12 | 6.5 | 2 | 1.4 | Inf | 17 | Inf | 0.99 | 1 | 4.1 | 1.1 | 1.2 | 0.96 | 4.8 | 6 | 0.97 | 0.94 | 986 | 1.3 | 0.46 | 0.16 | 0.1 | Inf | 1.7 | 6.9 | Inf | Inf | 0.99 | 1.1 | 1.7 | 1 | 1 | 3 | 0.94 |
| | MMRD (Sig6) = 0 (0%) | 0 | 0 | 0 | 0 | 0 | 0 | 0 | 0 | 0 | 0 | 0 | 0 | 0 | 0 | 0 | 0 | 0 | 0 | 0 | 0 | 0 | 0 | 0 | 0 | 0 | 0 | 0 | 0 | 0 | 0 | 0 | 0 | 0 | 0 | 0 | 0 | 0 | 0 | 0 | 0 |
| | UV (Sig7) = 24517 (62.11%) | 19 | 1790 | 226 | 100 | 106 | 80 | 2.7 | 0.99 | 26 | 6.4 | 447 | 401 | 2043 | 38 | 26 | 63 | 43 | 23 | 58 | 35 | 353 | 0.97 | 18 | 160 | 29 | 7.5 | 22 | 17 | 24 | 62 | 327 | 4e+04 | 147 | 89 | 92 | 94 | 0.33 | 0.48 | 231 | 1 |
| | ROS/5FU (Sig17) = 1038 (2.63%) | 0.97 | 200 | 0.99 | 1.9 | 1.5 | 0.95 | 0.91 | 0.95 | 0.92 | 0.94 | Inf | 97 | 160 | 0.56 | 0.25 | 0.99 | 1 | 0.94 | 1 | 0.94 | 280 | 0.92 | 0.96 | 0.98 | 1 | 0.93 | 1.1 | 0.97 | 0.88 | 7 | 12 | 371 | 0.98 | 2.5 | 0.99 | 0.99 | 0.98 | 0.96 | 0.99 | 0.91 |
| **EVENT: Feature contributions** | | | | | | | | | | | | | | | | | | | | | | | | | | | | | | | | | | | | | | | | | |
| tmb | snv count = 39476 | | 0.2 | | | | 0.2 | | | | 1.1 | | 0.2 | 0.06 | | | | | | 1.9 | | | | | 0.4 | 1.4 | 5.2 | 4.2 | 13 | | | 0.9 | 0.4 | 3.1 | 2.2 | 0.9 | | 7 | 5.8 | 0.7 | |
| | indels per mb = 0.1 | | | | | | | | | | | 0.9 | | | 0.9 | 0.9 | 0.9 | | 0.9 | | | | | | | | | 1.1 | | | | | | | | | | | | | |
| trait | is male = TRUE | 0.4 | 1.8 | 0.8 | 0.5 | 1.5 | 0.8 | 1.1 | 0.8 | 0.06 | 0.1 | 0.9 | | 0.8 | 0.7 | 1.4 | 0.1 | 0.07 | 0.8 | 1.1 | 0.8 | 1.1 | 1.8 | 1.7 | | 1.5 | 0.6 | 1.4 | 0.9 | 1.1 | 1.3 | 1.1 | 1.6 | 1.3 | 0.7 | | 6.4 | 0.9 | 1.1 | 0.6 | |
| | whole genome duplication = TRUE | 1.3 | 0.2 | 0.7 | 0.9 | 0.6 | 1.1 | | 1.2 | 1.5 | 1.2 | 0.4 | | 0.9 | 1.1 | | 1.1 | 1.3 | 1.2 | | 1.1 | 0.9 | 0.7 | | | | 1.5 | | | 0.5 | | 2.7 | 0.6 | 0.7 | 1.2 | 1.4 | 0.9 | | 0.6 | 0.8 | 1.1 |
| driver (DL) | ALB indel (1) | | | | | | | | 2 | | | | | | | | | | 13 | 116 | | | 1.1 | | | | | | | | | | | | | | | | | | |
| | APC mut (absent) | 0.9 | | | | | | | | | | | | | 0.6 | 0.9 | 1.1 | 1.1 | 0.9 | | | | 1.1 | 1.1 | | | | | 1.2 | | | | | | 1.1 | 0.9 | | | | | |
| | BRAF mut (1) | 1.5 | | | | | 0.9 | | | 0.5 | | 0.6 | 0.6 | 11 | 8.9 | | | 4.3 | 4.5 | 0.9 | 2.5 | | 16 | 0.6 | 0.8 | | 5.9 | 0.7 | 1.1 | 3.7 | | | | | 3.4 | | | 49 | 0.4 | 23 | 1.3 |
| | CDKN2A mut (1) | | 0.6 | | 1.7 | | 1.6 | 2.6 | 1.8 | | 0.6 | 3 | 0.2 | | 0.2 | 1.2 | 0.4 | 0.5 | 2.4 | 0.6 | 2.1 | 0.9 | | 1.2 | 0.1 | 1.5 | 1.2 | 1.2 | 0.5 | 0.4 | 2.4 | | | | 0.6 | 1.4 | 0.3 | 1.2 | | | 1.8 |
| | PIK3CA mut (absent) | 0.9 | | | | 0.9 | | 1.2 | | 0.9 | 0.7 | 0.9 | | | 0.9 | 0.9 | 0.8 | | | | | | 0.7 | 0.8 | | | | | 1.1 | | 1.2 | | | 1.1 | 1.3 | | | | 1.2 | | 0.9 |
| | PTEN mut (1) | 1.6 | 0.7 | 2.8 | 2 | 0.2 | 2.9 | | 0.8 | 2.9 | 2.8 | 4.4 | | | | | 5.8 | | 0.8 | 0.9 | 0.7 | | 1.7 | 0.8 | 1.2 | | 0.8 | 1.7 | 0.6 | 0.4 | 0.3 | | | 0.2 | 1.7 | 0.9 | 4.5 | 1.4 | 1.3 | 0.2 | |
| | SF3B1 mut (0.1) | | | | | | | | | | | | | | | | | | 1.2 | | | | | | | | | | | 1.2 | | | | | 1.3 | | | 1.3 | | | |
| | TERT mut (1) | 5.5 | | | 0.8 | | | 0.6 | | 0.3 | | 48 | 3.6 | | | 0.3 | 1.5 | | 1.1 | 4 | 0.4 | | | 3 | 2.3 | 3.4 | 0.6 | 0.06 | 0.06 | | 1.1 | | | 0.3 | 0.4 | 0.9 | | 13 | 13 | 21 | 34 |
| | TP53 mut (absent) | | 1.2 | 2 | 0.7 | | 0.7 | 1.3 | 1.4 | 0.4 | | 0.7 | 1.8 | | 0.8 | 0.9 | 0.7 | 0.5 | 1.1 | 1.1 | 0.6 | 3.6 | 0.5 | | 0.9 | 1.9 | | 0.7 | 0.4 | | 2.6 | 1.1 | | 1.5 | 5.2 | 1.4 | 1.3 | 2.7 | 0.7 | 0.9 | 0.9 |
| sv | LINE = 3 | 0.6 | 1.2 | 1.9 | 1.4 | | 1.1 | 1.1 | | 1.2 | | 1.5 | 1.1 | | 0.5 | 0.5 | 0.8 | 0.8 | | 1.1 | 0.9 | | | 0.5 | 0.8 | | | 0.5 | | 1.4 | 1.3 | | 2.6 | 1.4 | | 0.9 | 0.6 | 1.4 | 0.7 | | 0.5 |
| | SIMPLE DEL 20KB 1MB = 26 | 1.2 | 0.2 | | 1.3 | | 1.8 | | 1.2 | 1.2 | | 0.9 | 0.4 | 0.9 | 1.5 | 1.1 | | 1.3 | 1.1 | | | | | 1.2 | | 0.7 | 0.8 | | 0.5 | 1.9 | 1.8 | 0.3 | 0.2 | 0.4 | 0.5 | 0.6 | | | 0.8 | 0.5 | |
| | SIMPLE DUP 32B 200B = 6 | 0.8 | 0.9 | | 1.4 | 1.3 | 0.9 | | | | | 1.1 | 0.8 | | 1.1 | | 0.9 | 0.8 | | | | | 1.2 | | 2 | 2.5 | | | | 0.7 | 0.8 | | 0.7 | | | 1.2 | | 1.3 | | 1.3 | |
| | SIMPLE DUP 100KB 5MB = 2 | | 2.9 | | 1.3 | 0.6 | | 0.9 | 0.9 | 0.6 | 0.7 | 0.9 | 0.5 | | 1.1 | 0.9 | 0.5 | 0.6 | 0.8 | | | 1.3 | 0.7 | 1.2 | 2.2 | | | | | 1.8 | | | | | 1.2 | 1.2 | 0.7 | 0.8 | 1.2 | | 0.9 |
| | MAX COMPLEX SIZE = 8 | 0.9 | 0.3 | 1.1 | | 0.7 | 0.7 | 0.8 | | | 0.8 | | | 1.7 | | | 1.6 | 1.6 | 0.9 | | | | | | 1.5 | | 0.8 | | | 1.3 | 0.8 | 2.6 | 1.6 | 1.2 | 0.5 | 1.1 | 0.9 | 0.8 | | 1.1 | 0.9 |
| | TELOMERIC SGL = 0 | 0.9 | | | 0.7 | 0.9 | 0.8 | 0.7 | 0.8 | 1.2 | | | | | | | | 1.1 | | | | | | 1.1 | 0.9 | | | | 1.2 | | | | | | | | | 0.8 | | | |
| **DNA COMBINED: Training set performance** | | | | | | | | | | | | | | | | | | | | | | | | | | | | | | | | | | | | | | | | | |
| training set | Total no. of samples | 128 | 9 | 66 | 80 | 59 | 47 | 37 | 157 | 183 | 908 | 159 | 138 | 58 | 837 | 349 | 85 | 320 | 131 | 341 | 372 | 10 | 26 | 101 | 44 | 277 | 254 | 78 | 56 | 216 | 77 | 12 | 18 | 56 | 46 | 118 | 607 | 408 | 49 | 71 | 241 |
| | Recall (prop. of total correct) | 0.75 | 0.44 | 0.95 | 0.79 | 0.86 | 0.57 | 0.35 | 0.66 | 0.7 | 0.94 | 0.95 | 0.94 | 0.74 | 0.96 | 0.85 | 0.6 | 0.91 | 0.54 | 0.96 | 0.88 | 0.5 | 0.23 | 0.66 | 0.75 | 0.95 | 0.92 | 0.69 | 0.84 | 0.99 | 0.92 | 0.75 | 0.61 | 0.79 | 0.74 | 0.81 | 0.99 | 0.99 | 0.73 | 0.72 | 0.88 |
| | Precision (prop. of predicted correct) | 0.78 | 0.8 | 0.91 | 0.72 | 0.8 | 0.75 | 0.37 | 0.66 | 0.77 | 0.91 | 0.93 | 0.85 | 0.9 | 0.96 | 0.87 | 0.8 | 0.85 | 0.73 | 0.93 | 0.87 | 0.56 | 0.4 | 0.59 | 0.89 | 0.95 | 0.9 | 0.79 | 0.87 | 0.96 | 0.92 | 0.64 | 0.5 | 0.79 | 0.76 | 0.73 | 0.96 | 0.96 | 0.82 | 0.85 | 0.92 |

**Probability**
1.00, 0.75, 0.50, 0.25, 0.00

**Quantile in subtype cohort**
- >0 - 0.95 (in expected range)
- 0.95 - 1.2 (above expected range)
- >1.2 (well above expected range)

**Odds ratio (subtype / not subtype)**
100, 10, 1, 0.1

**Metric value**
1.00, 0.75, 0.50, 0.25, 0.00

### Quality Control

#### COLO829v012T: PASS

| | Tumor | Normal |
| --- | --- | --- |
| **Mapping** | | |
| Mean coverage | 107.8 | 36.4 |
| Mapped proportion | 99.3% | 99.3% |
| Coverage >10x | 96.8% | 96.8% |
| Coverage >20x | 96.5% | 92.8% |
| Coverage >30x | 96.3% | 82.1% |
| Coverage >60x | 93.9% | 0.6% |
| Coverage >100x | 58.8% | 0.1% |
| Coverage >250x | 0.3% | 0.0% |
| Low qual. bases | 0.0% | 0.0% |
| Low map qual. reads | 3.6% | 3.6% |
| Duplicate reads | 15.7% | 13.0% |
| Dual-strand reads | 0.0% | 0.0% |
| **Copy number** | | |
| Ploidy | 3 | |
| Purity | 99.0% | |
| LOH | 15.2% | |
| Deleted genes | 4 | |
| Unsupported CN segs | 0 | |
| **Contamination** | | |
| Tumor in normal | 0.0% | |
| Other DNA | 0.0% | |
| **Mutational burden** | | |
| SNVs/indels per MB | 14.3 | |
| MS indels per MB | 0.079 | |
| SVs per MB | 0.041 | |

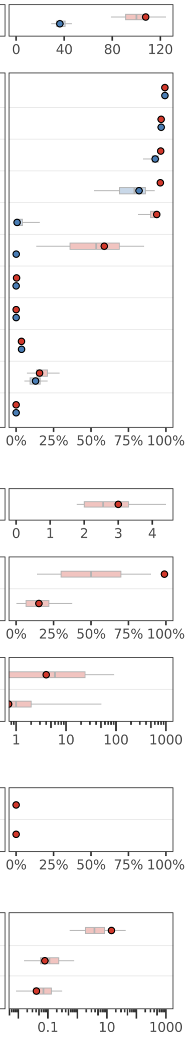


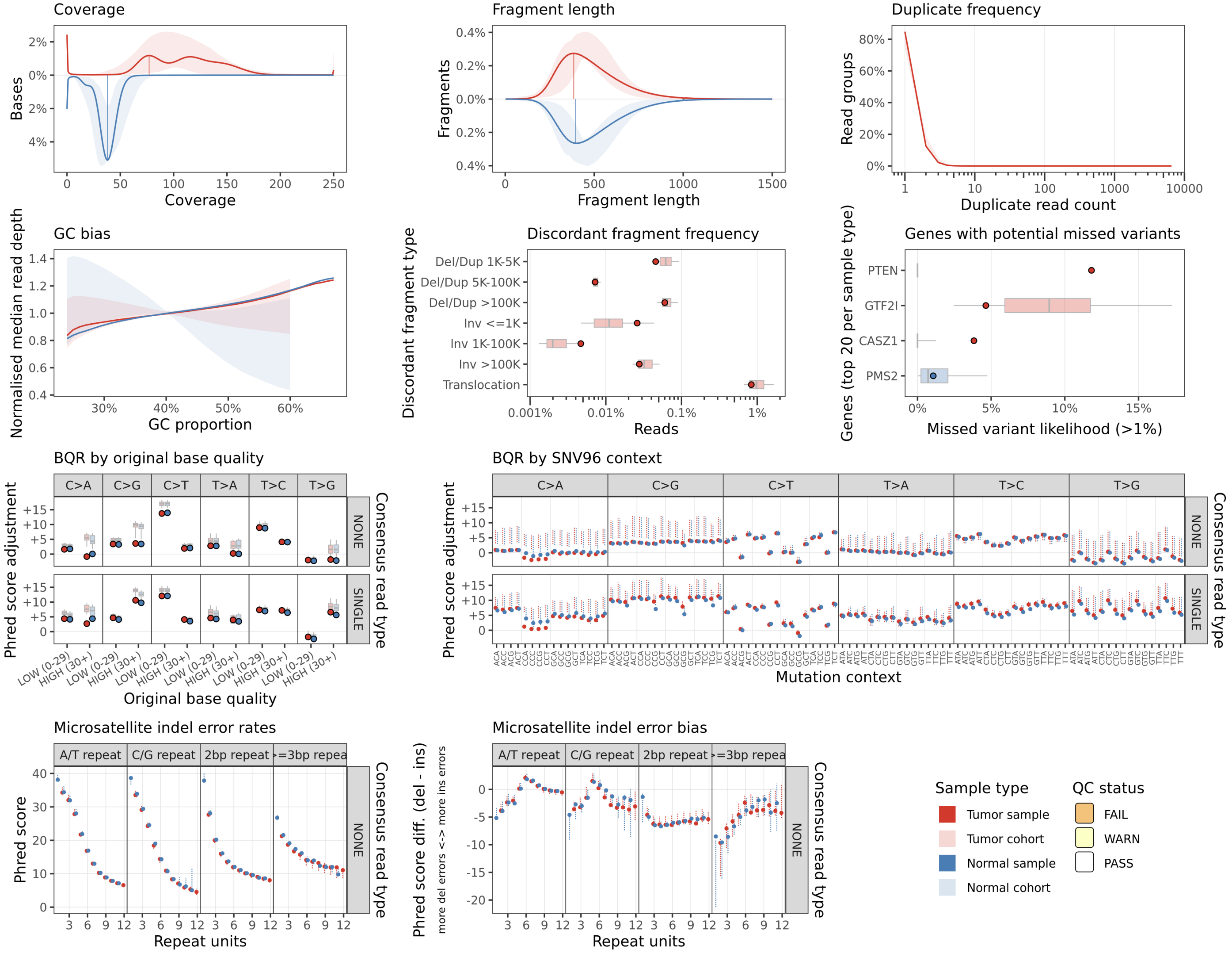

#### Purity and Ploidy

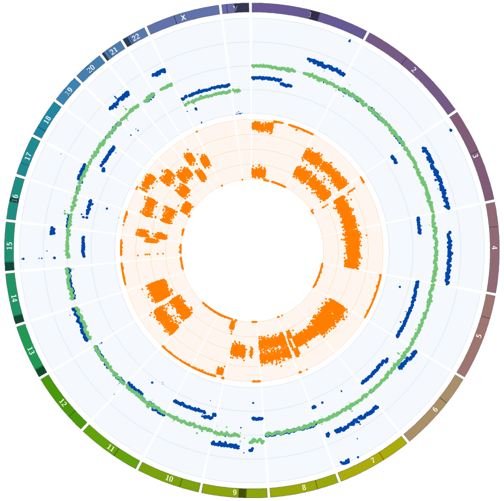


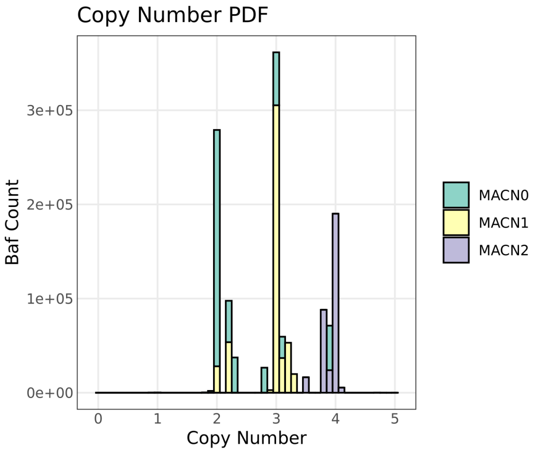


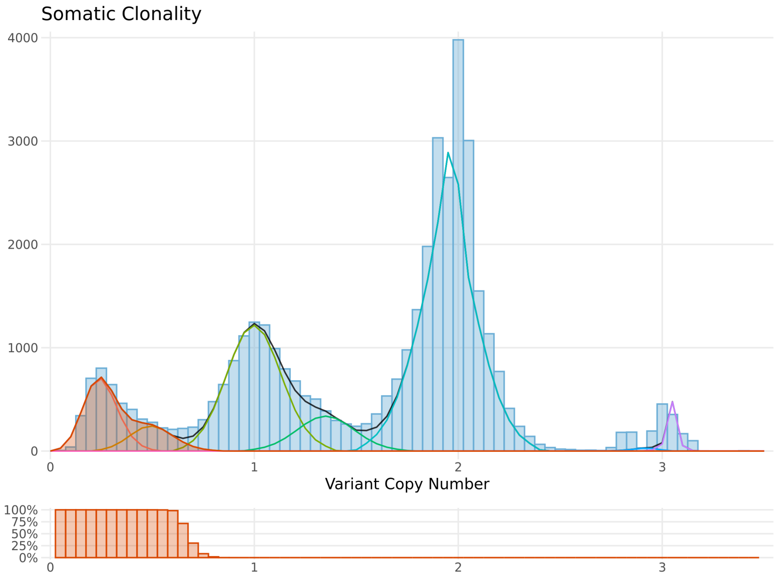


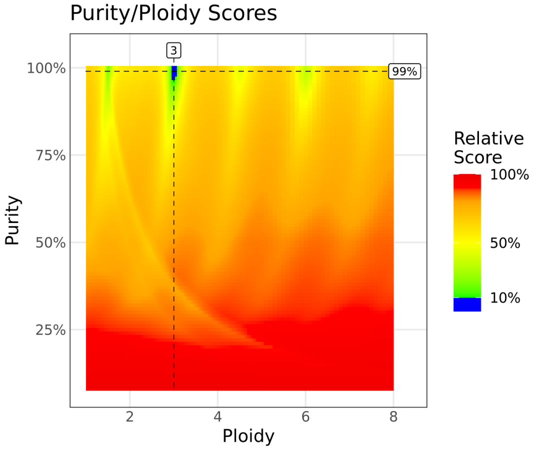


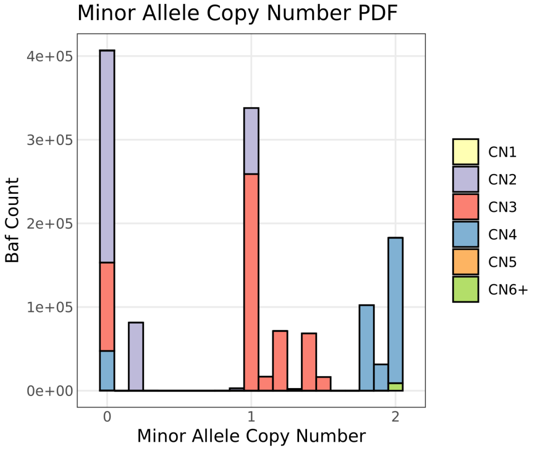


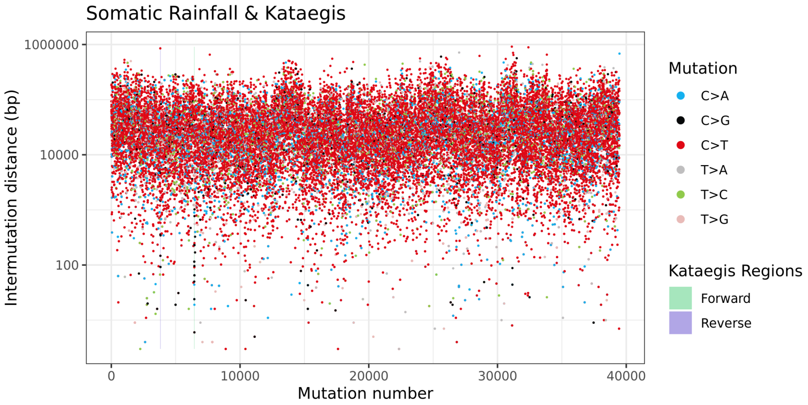
